# How activity-dependent spike shape dynamics gate the burstlet-to-burst transition in breathing rhythms

**DOI:** 10.64898/2026.12.20.775593

**Authors:** Ryan S. Phillips, Sushmita John, Jonathan E. Rubin

**Affiliations:** Norcliffe Foundation Center for Integrative Brain Research, Seattle Children’s Research Institute, Seattle, WA 98101, USA; Department of Mathematics, University of Pittsburgh, Pittsburgh, PA 15260, USA

**Keywords:** central pattern generators, respiratory networks, conductance-based modeling, fast–slow analysis, action potential waveform

## Abstract

Breathing depends on rhythmic activity generated by the preBötzinger complex (preBötC). Two dominant theories of respiratory rhythmogenesis are the pacemaker hypothesis, positing that intrinsic, persistent sodium current (INaP)-dependent bursting drives the rhythm, and burstlet theory, framing the rhythm as an emergent network property. Although formulated as a theory of rhythm generation, burstlet theory is named for one of two network-level manifestations – low-amplitude burstlets versus high-amplitude bursts – of the rhythmic events. The theory proposes that rhythm generation results from intensification and synchronization of network-wide pre-inspiratory spiking, with the degree of synchrony dictating the burstlet-to-burst transition. We recently showed that conditional spike shape properties can gate intrinsic bursting and tune rhythm generation along a continuum spanning pacemaker-like and network-like regimes, revealing degenerate modes of rhythm generation. Here, we investigate whether short-term, activity-dependent spike shape dynamics, previously shown to convert tonic spiking into ramping bursts in isolated preBötC neurons, can support burstlet- and burst-like oscillations in a network. We show that activity-driven spike shape changes can interact with INaP to dynamically shift a model preBötC neuron’s bifurcation structure from supporting tonic spiking to supporting ramping bursts. Within a network, this mechanism produces mixtures of oscillations analogous to burstlets and bursts, with events determined by the coherence of transitions through bifurcation regimes, rather than by spike-time synchrony directly. These results identify activity-dependent spike shape dynamics as a source of burstlet-to-burst transitions that complements network- and calcium-based effects, highlighting degeneracy as a unifying principle in preBötC function across both rhythm generation and network-level dynamics.

## INTRODUCTION

Rhythmic motor behaviors such as walking, chewing, and breathing are produced by central pattern generators (CPGs), neural circuits capable of generating patterned, rhythmic output in the absence of rhythmic input (Marder and Bucher, 2001; Grillner, 2006). Understanding how such circuits generate rhythms remains a fundamental question in neuroscience, and breathing provides a tractable substrate for investigating this question: it involves continuous signaling and its core rhythmogenic circuit can be isolated in a brainstem slice that remains rhythmically active (Smith et al., 1991). This circuit, the preBötzinger complex (preBötC), is a small bilateral network in the ventrolateral medulla that is necessary for inspiratory rhythmicity in vitro and for breathing in vivo (Smith et al., 1991; Gray et al., 2001; McKay et al., 2005; Tan et al., 2008). How the preBötC generates its rhythm has long been debated (Smith et al., 1991; Rekling and Feldman, 1998; Feldman and Del Negro, 2006), with two frameworks dominating the field. In their strongest forms, these stake out opposing positions. The pacemaker hypothesis holds that the rhythm is fundamentally cellular, generated by a subset of neurons endowed with intrinsic, persistent sodium current (*I*_*NaP*_)-dependent bursting that drives, or paces, the surrounding network (Butera et al., 1999a; Del Negro et al., 2002a; Peña et al., 2004). Burstlet theory, in contrast, frames the rhythm as an emergent network property that arises from recurrent excitation among preBötC neurons rather than from dedicated pacemaker neurons or specialized intrinsic currents (Kam et al., 2013a; Del Negro et al., 2018). The difficulty in resolving this debate stems in part from a body of seemingly contradictory experimental results, which may themselves reflect mechanistic degeneracy, in which overlapping cellular and network processes can produce the same output and hence render necessity- and sufficiency-based tests hard to interpret (Calabrese and Marder, 2025). A possible resolution lies in the idea that the two frameworks may in fact be complementary rather than mutually exclusive.

The pacemaker theory is relatively easy to understand. Intrinsic neuronal bursting is a well-established and well-understood property (Ermentrout and Terman, 2010; Bertram and Rubin, 2017). It has long been known that intrinsic bursting of a small subset of neurons in a network can recruit the network’s other neurons to burst as well, with at least burst-level (if not spike-level) synchrony across the full population (Butera et al., 1999b; Rubin and Terman, 2002). Alternatively, although fundamentally a theory of rhythm generation, burstlet theory is named for a type of network-level occurrence, the low-amplitude burstlet. In this framework, the burstlet is the rhythmogenic event, whereas full, high-amplitude burst generation is a separable, suprathreshold process required to convert the underlying rhythm into motor output (Kam et al., 2013a; Del Negro et al., 2018; Kallurkar et al., 2019; Sun et al., 2019). Both burstlet and burst cycles begin with a low-amplitude pre-inspiratory activity ramp. This ramp is cast as an emergent network process, in which sparse early spiking percolates through the preBötC population via recurrent excitation (Rekling and Feldman, 1998; Kam et al., 2013b; Del Negro et al., 2018). The early ramp is statistically indistinguishable whether a cycle remains a burstlet or proceeds to a burst, with the two diverging only later and the outcome varying in a seemingly stochastic way from cycle to cycle (Kam et al., 2013a; Kallurkar et al., 2019). Burstlet theory attributes the conversion to a threshold crossing in pre-inspiratory spike-time synchrony, inferred from increasingly correlated synaptic input among rhythmogenic neurons; once this synchrony crosses a tipping point, the burstlet triggers a full burst (Ashhad and Feldman, 2020; Ashhad et al., 2022). This emergent framework is presented as standing in direct opposition to the pacemaker hypothesis, holding that neither intrinsic bursting nor the *I*_*NaP*_ that supports it is obligatory for the rhythm (Del Negro et al., 2018; Ashhad et al., 2022; da Silva et al., 2023).

We recently proposed a reconciliation of these opposing views (Phillips and Baertsch, 2024). Using a computational model of the preBötC, we found that a neuron’s spike shape, specifically the height of its action potential and the depth of its afterhyperpolarization, regulates whether it can intrinsically burst. This mechanism provided a way to dissociate the role of intrinsic bursting from that of *I*_*NaP*_ . The standard *I*_*NaP*_ -based model of the preBötC (Butera et al., 1999a,b) is widely regarded as the embodiment of the pacemaker hypothesis because it is built around intrinsically bursting neurons. However, by manipulating spike shape alone, leaving *I*_*NaP*_ intact, we eliminated intrinsic bursting among the constituent neurons of that model. Despite the loss of intrinsic bursting, the network remained rhythmic and produced new dynamics, including gradual cellular ramping, consistent with observations cited in support of emergent, network-based frameworks of rhythm generation. Therefore, in this model, the rhythm depended both on *I*_*NaP*_ and network interactions but not on intrinsic bursting. Moreover, simulating factors known to impact spike shape, including temperature, extracellular potassium, hypoxia, and neurodevelopment, reproduced the changes in network dynamical properties reported under comparable in vitro perturbations. Together, these results suggest that intrinsic bursting is a conditional phenotype, and that the preBötC respiratory network can shift between modes emphasizing cellular or network mechanisms without either mode individually constituting the mechanism of rhythm generation. With this framing, pacemaker-like and network-like mechanisms are endpoints of a single continuum rather than mutually exclusive alternatives. Recent reviews have converged on this interdependent view, both from within the field (da Silva Junior et al., 2025) and from outside it, where it is presented as a bridge between the competing theories (Calabrese and Marder, 2025). This synthesis, however, does not explain the phenomenon that gives burstlet theory its name: the generation of distinct burstlets and bursts. The mechanistic underpinnings of this distinction remain unresolved, with the switch most often attributed to the emergence of sufficient pre-inspiratory spike-time synchrony (Ashhad and Feldman, 2020; Ashhad et al., 2022).

We propose that the same spike shape property that gates intrinsic bursting could also gate the burstlet-to-burst transition. In Phillips and Baertsch (2024), spike shape was held fixed, but in most neurons it is not: action-potential height and afterhyperpolarization change with recent activity, with spike height commonly declining as firing is sustained (Bean, 2007). Such changes are directly visible in intracellular recordings of preBötC neurons (Yamanishi et al., 2018; Thoby-Brisson and Ramirez, 2001; Tryba et al., 2003; Peña et al., 2004). We would predict that this decline could carry a neuron from tonic spiking into bursting. Indeed, in previous work (John et al., 2024) we showed an example of this effect: activity-dependent changes in spike height and in afterhyperpolarization, which diminishes as activity-driven extracellular potassium accumulation raises the potassium reversal potential (Abdulla et al., 2022), drive a single model neuron from slow tonic spiking through a gradual acceleration into a burst, resulting in a ramping burst pattern. Within each ramping burst, the slow early spiking resembles the low-amplitude pre-inspiratory phase of a network cycle, and the accelerating discharge that follows resembles the full inspiratory burst. This progression is intrinsic, driven by spike shape changes that accumulate through the neuron’s own autonomous firing. Moreover, in the network model of Phillips and Baertsch (2024), tall spikes (no intrinsic bursting) produced low-rate, burstlet-like rhythms and smaller spikes (intrinsic bursting) produced higher-rate, burst-like activity, placing the burstlet and burst extremes at the two ends of the spike shape continuum. Because such spike shape changes accumulate with spiking, we hypothesize that recurrent excitation within a network could drive the same progression, allowing this mechanism to gate the transition between the low-amplitude spiking of a burstlet and a full inspiratory burst.

To test this mechanism, here we present computational analyses that progress from the single neuron to the network. Using a fast–slow decomposition, we show that activity-dependent spike-shape changes interact with *I*_*NaP*_ to reshape a model preBötC neuron’s bifurcation structure, carrying the neuron from tonic spiking into ramping bursts (consistent with John et al., 2024; Abdulla et al., 2022). When such neurons are embedded in a recurrently coupled network of neurons drawn from a single homogeneous population, we find that the network produces a mixture of low- and high-amplitude oscillations analogous to burstlets and bursts. We demonstrate that whether a given cycle remains a burstlet or grows into a burst is set not by spike-time synchrony but by the coherence with which the neurons move through a dynamically changing bifurcation structure. These results identify activity-dependent spike-shape dynamics as a candidate mechanism for the burstlet-to-burst transition.

## RESULTS

### Spike shape regulates intrinsic bursting

As in previous work (Phillips and Baertsch, 2024), we manipulated spike shape with two tailored currents, *I*_*SPK*_ and *I*_*AHP*_, which activate only above about -40 mV. Positive conductances increase spike amplitude (*g*_*SPK*_) or afterhyperpolarization (AHP) depth (*g*_*AHP*_), respectively. These added currents provide phenomenological control of spike shape rather than representing specific native ion channels. Negative conductances allow us to reduce spike amplitude or AHP depth within the same framework, analogous to subtracting a modeled current using dynamic clamp. Because both currents activate only during spikes, neither positive nor negative conductances alter the neuron’s excitability (Fig. 1A & B).

**Figure 1.**
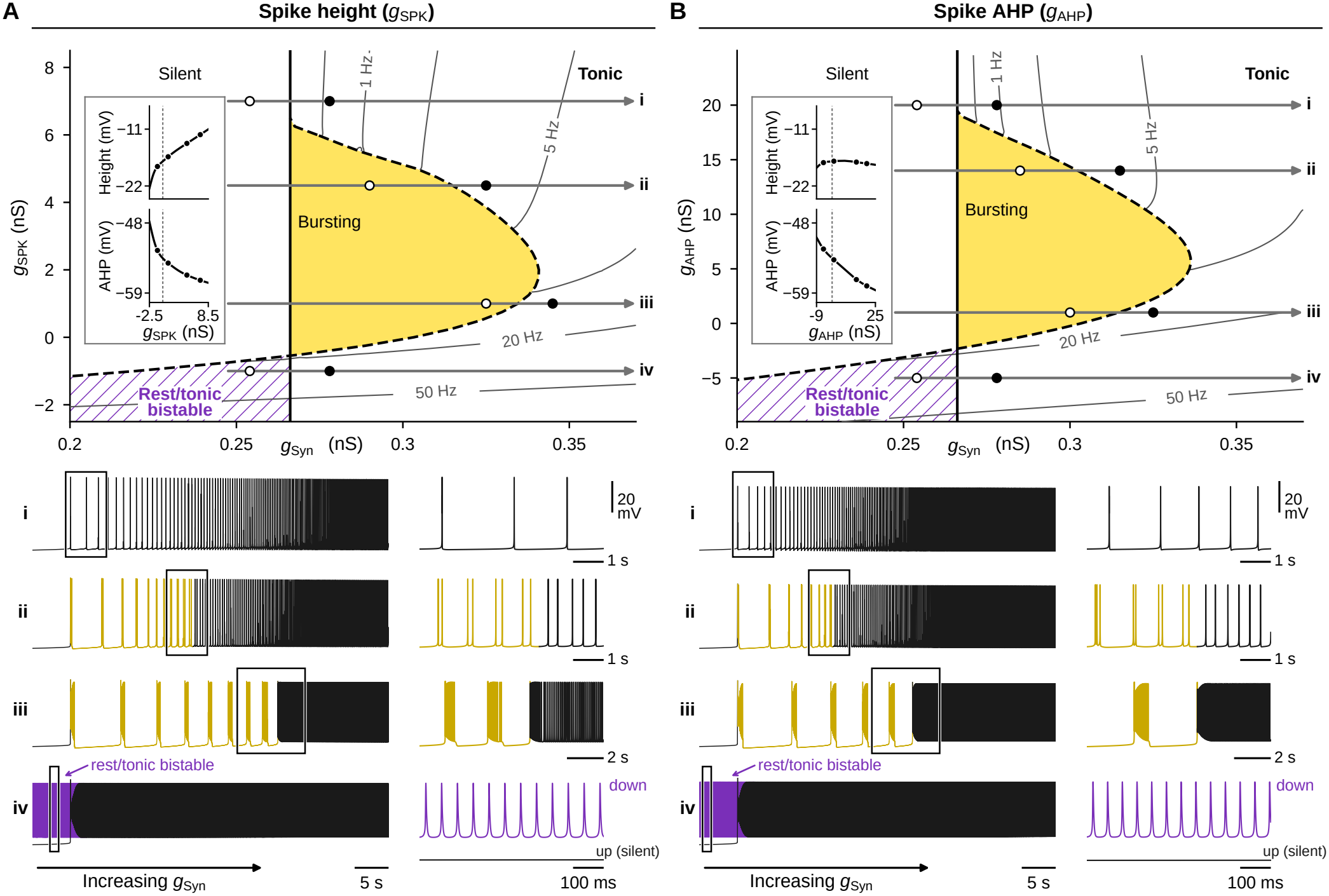
Spike height and AHP regulate intrinsic bursting. (A) Spike height (*g*_*SPK*_); (B) spike AHP (*g*_*AHP*_). (Top) Activity modes versus tonic drive (*g*_*Syn*_): bursting (yellow), rest/tonic bistability (purple hatching), silent (left of solid line) and tonic (right). Solid line: onset of spiking, at the same *g*_*Syn*_ for all *g*_*SPK*_ and *g*_*AHP*_ . Dashed line: edge of the bursting and bistable regions. Grey curves: tonic firing rate contours. Insets: changes in spike shape features. Open and filled circles mark the paired lower and higher tonic-drive values (*g*_*Syn*_), respectively, compared in Fig. 2E (spike height) and SI Appendix, Fig. S1 (AHP). The parameter maps can be explored in the interactive supplement to Figs. 1–2 (fig1_fig2_interactive.html). (Bottom) Traces during a slowly increasing *g*_*Syn*_ ramp (2.3 pS s^*−*1^) at the conductance values marked i–iv above (yellow, bursting) from the values marked with white circles to those marked with black, with zoomed views at right. In case iv, the main traces are overlaid. Time advances left to right as *g*_*Syn*_ increases (black) and right to left as *g*_*Syn*_ decreases (purple). The insets show both traces at the same *g*_*Syn*_ value, with time advancing left to right.

We characterized activity as a function of a tonic excitatory synaptic drive (*g*_*Syn*_) that served as a simple representation of outside input. With *g*_*SPK*_ = *g*_*AHP*_ = 0 nS, increasing *g*_*Syn*_ moves the neuron from silence to bursting to tonic spiking. Consistent with unchanged excitability, spiking begins at the same *g*_*Syn*_ for every *g*_*SPK*_ and *g*_*AHP*_ (Fig. 1A & B, solid line). In contrast, the range of bursting depends strongly on spike shape (yellow regions). As *g*_*SPK*_ or *g*_*AHP*_ increases from 0 nS, this range first widens and then shrinks until bursting is lost, and slightly negative conductances abolish bursting as well. Intrinsic bursting is therefore confined to a bounded range of *g*_*SPK*_ and *g*_*AHP*_, so bursting is sensitive to small changes in spike shape (Fig. 1A & B).

Spike shape also changes how the neuron moves between activity modes, which was not examined previously (Fig. 1A & B, enlarged traces i–iv). At the transition from bursting to tonic spiking, two patterns occur. For larger *g*_*SPK*_ or *g*_*AHP*_ (ii), the number of spikes per burst decreases smoothly as *g*_*Syn*_ slowly increases, eventually reaching doublet bursts (two spikes per burst) before the neuron transitions to tonic spiking. For smaller *g*_*SPK*_ or *g*_*AHP*_ (iii), bursting instead ends abruptly in what appears to be a burst that fails to terminate. The onset of spiking also depends on spike shape. At high *g*_*SPK*_ or *g*_*AHP*_ (i), the firing rate rises smoothly from zero as *g*_*Syn*_ increases (grey rate contours), so arbitrarily low rates are possible with fine tuning of *g*_*Syn*_. At low conductances (iv), the neuron instead jumps from rest directly to tonic spiking at a nonzero rate. Its first spikes are fast (80–130 Hz), but firing slows within a few seconds to a steady rate of about 20 Hz in iv, rising to ∼65 Hz for the most negative conductances shown (below 50 Hz rate contours). Once spiking, the neuron keeps spiking as *g*_*Syn*_ decreases back across this onset, and then stops abruptly, again from about 20 Hz, at a lower *g*_*Syn*_ corresponding to the dashed curve. Rest and tonic spiking therefore coexist in this range (purple hatching), and which activity state occurs depends on initial conditions. Spike shape thus switches the neuron between the two classes of spiking onset defined by Hodgkin: class I, in which firing can begin at arbitrarily low rates, and class II, in which it begins at a nonzero rate (Ermentrout and Terman, 2010). These changes in the transitions between modes point to a change in the model’s underlying bifurcation structure, which we examine next.

#### Spike shape regulates intrinsic bursting by altering bifurcation structure

To explain how spike shape alters the activity patterns in Fig. 1, we used bifurcation analysis to construct a geometric map of the neuron’s possible resting and spiking behaviors (Fig. 2). We held the slow inactivation variable of persistent sodium current, *h*_*NaP*_, fixed and identified the activity sustained at each value (see SI Appendix, Methods). Higher *h*_*NaP*_ means less inactivation and more available persistent sodium current. The diagram shows resting membrane potentials (equilibria) and the voltage maxima and minima of sustained spiking (periodic orbits, P). Marked points identify where these states appear, disappear, or change stability (bifurcations; Fig. 2A).

**Figure 2.**
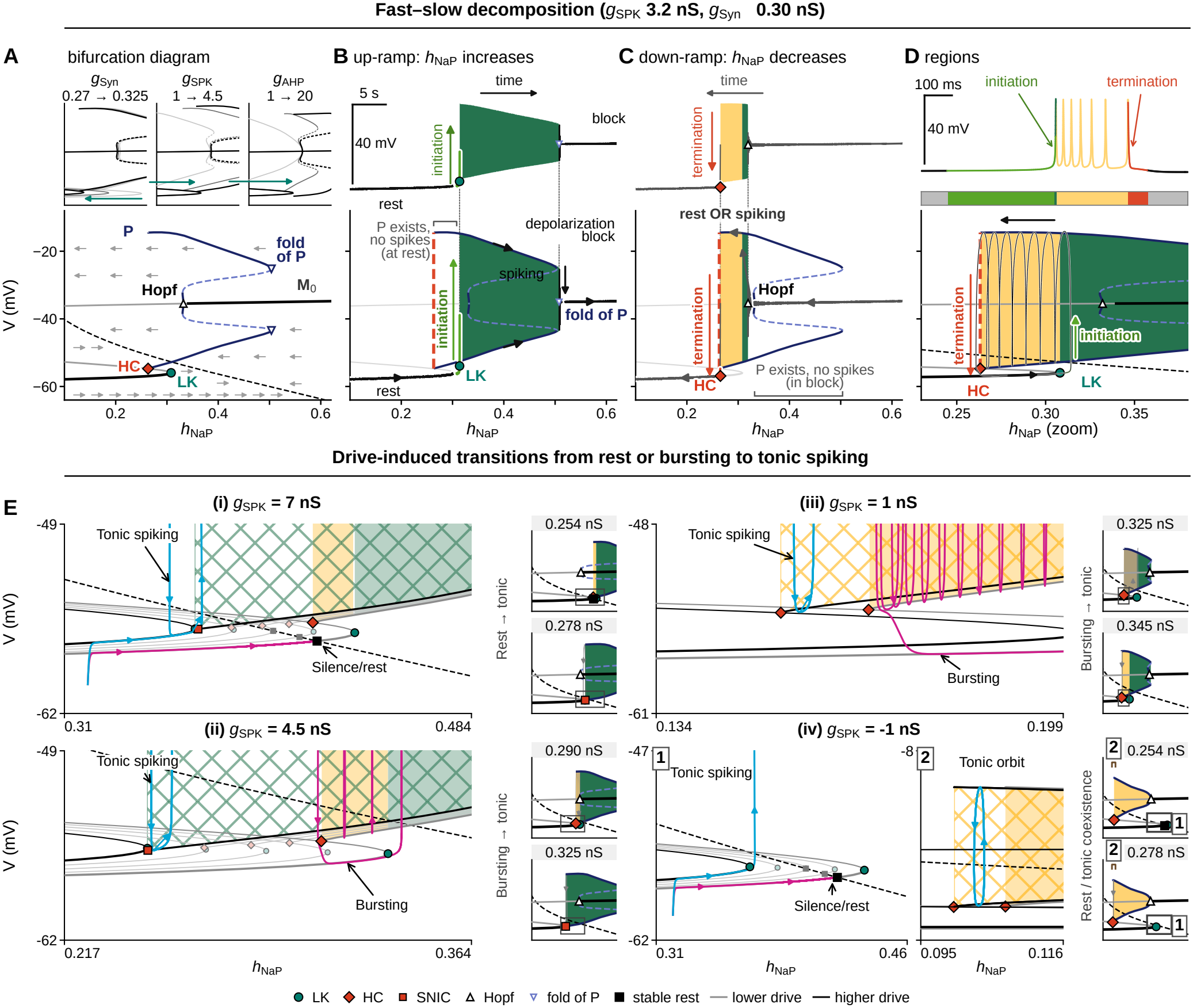
Spike shape changes the bifurcation structure underlying neuronal activity. (A) Fast-subsystem equilibria and periodic orbit families; miniatures show changes with tonic drive, spike height, and AHP. Black/gray equilibrium branches indicate stable/unstable equilibria; solid/dashed periodic-orbit branches indicate stable/unstable periodic orbits. The dashed *h*_*NaP*_ -nullcline marks steady-state inactivation; arrows show slow *h*_*NaP*_ drift. (B,C) Increasing and decreasing *h*_*NaP*_ ramps. (D) A full-model burst on the regime map, with an enlarged *h*_*NaP*_ axis. Light green marks spike initiation from departure from the lower silent branch to the first upward crossing of *−*35 mV. The classification rules are detailed in the SI Appendix and illustrated in Fig. S7. (E) Examples i–iv show transitions across the activity boundaries marked in Fig. 1A for the spike-height cases. Increasing tonic drive takes the neuron from rest to tonic spiking in i and iv, and from bursting to tonic spiking in ii and iii. In each example, the small panels at right show the full diagrams at lower drive (top) and higher drive (bottom). The larger plots overlay the boxed regions to show how the bifurcation structure and the neuron’s trajectory change with drive. Gray curves, solid yellow (rest or spiking) or dark green (spiking) shading, and magenta trajectories indicate lower drive. Black curves, crosshatching in the same colors, and cyan trajectories indicate higher drive. In iii and iv, the cyan tonic orbit lies just to the right of the higher-drive homoclinic point (HC). In iv, box 1 enlarges the resting branch near the knee, and box 2 enlarges the region around HC, where the tonic orbit is visible. For the corresponding AHP cases, see SI Appendix, Fig. S1. The interactive supplement (fig1_fig2_interactive.html) lets readers vary tonic drive and spike-shape conductance and follow the resulting voltage trajectory in the bifurcation diagram.

To connect this map to neuronal activity, we gradually increased *h*_*NaP*_, mimicking recovery from inactivation (Fig. 2B). Starting silent at low *h*_*NaP*_, the neuron depolarizes until the lower resting branch ends (at a fold, LK) and spiking begins. Further increases continue to depolarize the neuron until spiking stops in depolarization block (at a fold of periodic orbits). Reversing the ramp promotes persistent sodium inactivation and restores spiking as the depolarization-block state loses stability (at a Hopf bifurcation; Fig. 2C). Spiking continues below the threshold at which it began during the increasing ramp (LK; Fig. 2B), with increasingly long intervals between spikes before termination (at a homoclinic bifurcation, HC). The different switching thresholds reveal hysteresis and identify a region between HC and LK where either rest or spiking is possible, depending on preceding activity (bistability), as well as a region where either depolarization block or spiking is possible, between the fold of P and the Hopf. These imposed-ramp trajectories illustrate how activity relates to the fixed-*h*_*NaP*_ solutions calculated with AUTO; ongoing ramps induce similar switching, although it need not happen exactly at the bifurcation points.

When *h*_*NaP*_ evolves naturally, recovery and inactivation carry the neuron through portions of the same map explored by the imposed ramps (Fig. 2D). The slow variable relaxes toward its voltage-dependent steady-state value, defined by the *h*_*NaP*_-nullcline. During silence, recovery increases *h*_*NaP*_, moving the neuron along the lower resting branch toward LK, where spiking begins. During spiking, inactivation decreases *h*_*NaP*_, moving it toward HC, where spiking stops. Recovery then restarts the cycle.

Using this bifurcation framework, we next examined how spike shape and tonic drive alter neuronal activity, beginning with the rest-to-tonic transitions in Fig. 1 (Fig. 2E(i),(iv)). With large spike-height conductance (*g*_*SPK*_ = 7 nS), at low *g*_*Syn*_, the resting branch of the bifurcation diagram intersects the *h*_*NaP*_-nullcline to the left of LK. Recovery and inactivation balance below the threshold for spike initiation, keeping the neuron silent (at a stable fixed point), despite the available rest–spiking bistability. Increasing tonic drive shifts the resting branch and LK toward lower *h*_*NaP*_, removing this fixed point and allowing spiking to begin. LK and HC also merge (becoming a saddle-node on an invariant circle, SNIC). Tonic spiking results, due to a balance of recovery and inactivation along each spike, and can occur at arbitrarily low frequency depending on exact parameter values (class I excitability).

With reduced spike-height conductance (*g*_*SPK*_ = −1 nS), increasing drive also produces a rest-to-tonic transition, but rest–spiking bistability persists (Fig. 2E(iv)). Once spiking begins, recovery and inactivation balance during the active phase before the trajectory reaches HC (zero cycle-averaged slow drift). Persistent sodium current therefore does not inactivate sufficiently to terminate the active phase. Unlike (i), firing begins abruptly at a nonzero frequency (class II excitability). The increasing- and decreasing-drive ramps in Fig. 1 demonstrate coexistence of silence and sustained spiking over a range of tonic drive, with the outcome depending on preceding activity.

The bursting-to-tonic transitions also involve two mechanisms (Fig. 2E(ii),(iii)). At lower drive, LK and HC remain separated, allowing a burst of multiple spikes followed by a return to silence, as in Fig. 2D. Increasing drive at *g*_*SPK*_ = 4.5 nS brings these boundaries together (an HC-to-SNIC transition), progressively reducing the number of spikes per burst until tonic spiking remains (Fig. 2E(ii)). At *g*_*SPK*_ = 1 nS, sustained spiking instead emerges when recovery and inactivation balance during the active phase before the trajectory reaches HC (iii). As in (iv), the trajectory remains in the spiking regime and the burst fails to terminate.

Changing AHP depth produces qualitatively equivalent activity transitions through the same mechanisms (SI Appendix, Fig. S1). This bursting mechanism therefore depends on both rest–spiking bistability and slow recovery and inactivation that successively carry the neuron through spike initiation and termination without achieving a balance of persistent sodium inactivation and recovery within a single spike.

#### Spike shape dynamics allow for ramping bursts

The activity patterns in Figs. 1–2 arose with fixed spike-shape conductances. We next allowed *I*_*SPK*_ or *I*_*AHP*_ to inactivate during spiking, allowing *h*_2*SPK*_ or *h*_*AHP*_ to decrease and hence reduce spike height or AHP magnitude, respectively, with recovery during silence. These slow dynamics produced ramping bursts in both cases: slow initial spiking progressively accelerated into a burst, consistent with previous work (John et al., 2024; Abdulla et al., 2022). We focus on spike-height dynamics here (Fig. 3), as AHP dynamics produced a qualitatively equivalent mechanism (SI Appendix, Fig. S2). In the 2D activity map (Fig. 3A), with fixed *g*_*Syn*_ above the silent region, decreases in spike height moved the neuron from regions supporting tonic spiking into those supporting bursting, while increases in spike height induced a return to tonic spiking.

**Figure 3.**
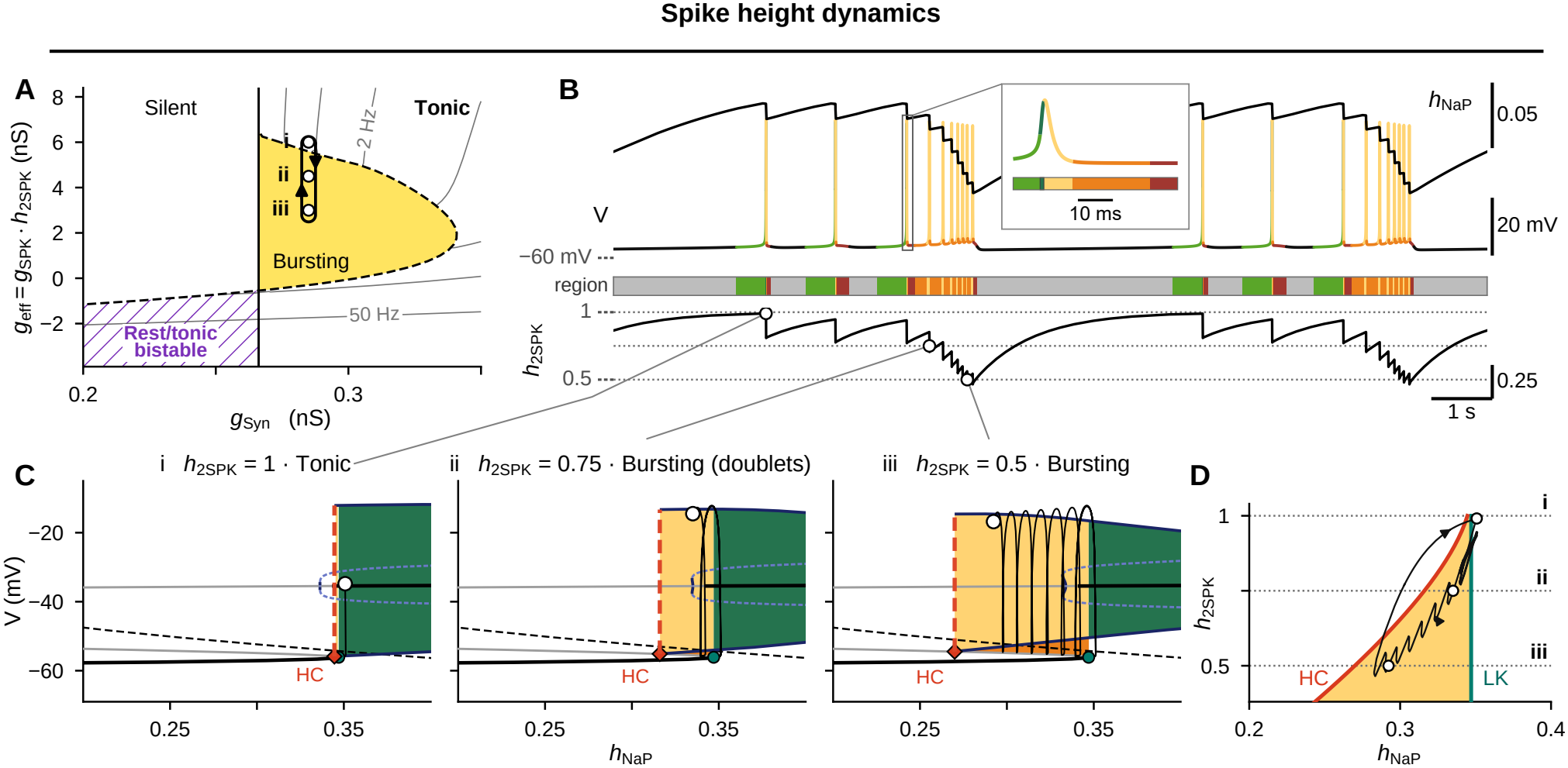
Activity-dependent spike-height changes enable ramping bursts. The isolated neuron receives tonic drive of 0.285 nS, with 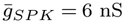 and 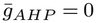. (A) Activity map versus tonic drive and effective *I*_*SPK*_ conductance, 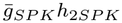 black loop, conductance excursion; yellow, bursting; hatching, rest/tonic bistability; gray contours, tonic firing rate. (B) Voltage, *h*_*NaP*_ (top), and *h*_2*SPK*_ (bottom) during two cycles. The bar tracks the trajectory through the regions of the bifurcation diagram (C) on the same time scale as the voltage trace. Dark green marks spiking, light green initiation, and yellow coexistence of rest and spiking. Orange marks trajectories below the orbit trough but above the middle branch in the coexistence region. Red marks termination. Rest is black on the trace and gray on the bar. The classification rules are detailed in the SI Appendix and illustrated in Fig. S7. (C) Bifurcation snapshots (i–iii) at the marked times in the first cycle, with the trajectory overlaid. (D) One cycle in the (*h*_*NaP*_, *h*_2*SPK*_) plane with lower-knee (LK) and homoclinic (HC) boundaries; dotted lines mark *h*_2*SPK*_ levels sampled in (B) and used for (C), with trajectory intersections with these levels indicated with open circles (also shown in (B)). For AHP dynamics, see SI Appendix, Fig. S2. For interactive versions of these plots, see the HTML supplement (fig3_interactive.html).

To understand the emergent spike patterns (Fig. 3B), we examined snapshots of the bifurcation structure throughout the cycle (Fig. 3C, i–iii). Recall that for high *g*_*SPK*_ and *g*_*Syn*_ with *h*_2*SPK*_ = 1, LK and HC come together (Fig. 2E(i),(ii)). During silence with high *h*_2*SPK*_, persistent sodium current recovers from inactivation, carrying the neuron along the lower resting branch toward spike initiation near LK. Since *h*_2 *SPK*_ is large, HC, which marks the spike termination boundary, is nearby, and initial spiking is slow (i). Spiking then progressively inactivates both *I*_*SPK*_ and *I*_*NaP*_ . *I*_*SPK*_ inactivation shifts HC toward lower *h*_*NaP*_, widening its separation from LK (ii–iii) and hence promoting sustained spiking that accelerates into a burst (Fig. 3B). Meanwhile, *I*_*NaP*_ inactivation decreases *h*_*NaP*_, moving the trajectory toward spike termination. With fixed spike shape (Fig. 2D), the trajectory crosses HC during the final spike’s downstroke. With dynamic spike height (Fig. 3C,D), the trajectory passes below the middle branch of the voltage nullcline during the final spike’s downstroke while still on the spiking side of HC. The moving HC boundary overtakes the trajectory only after the cell returns to the silent branch, where *h*_*NaP*_ and *h*_2*SPK*_ recover.

The (*h*_*NaP*_, *h*_2*SPK*_) plot tracks the trajectory alongside the changing positions of LK and HC, connecting snapshots i–iii within a cycle (Fig. 3D). Thus, spike shape inactivation provides intrinsic feedback that converts slow initial spiking into a ramping burst (Fig. 3B) by continually adjusting the conditions for spike termination.

#### Spike shape dynamics can gate the transition between small and large amplitude network oscillations (burstlets and bursts)

Ramping burst patterns at the cellular level are typically thought to arise as a consequence of an emergent, network-level mechanism of respiratory rhythm generation, where recurrent excitatory feedback is hypothesized to enable low-frequency tonic spiking (i.e., a burstlet, if occurring in multiple neurons) to accelerate into high-frequency bursts. Consequently, ramping burst patterns are not generally attributed to intrinsic cellular properties. Our findings in the previous section challenge this view, however, by demonstrating that ramping burst patterns can occur intrinsically (cf. Abdulla et al. (2022); John et al. (2024)). Specifically, we have seen that tonic spiking generated by the model neuron induces activity-dependent reductions in spike shape parameters, such as spike amplitude or the depth of afterhyperpolarization (AHP), which dynamically transition the neuron from tonic spiking into bursting, thereby giving rise to the ramping pattern. As a third possibility, which combines neuron-level biophysics and network interactions, it is plausible that excitatory network feedback could participate in driving spike shape reductions that are sufficient to produce ramping burst patterns. That is, we hypothesized that spike shape dynamics can gate the transition between tonic spiking and bursting at the cellular and network levels if intrinsic cellular spiking elicits recurrent excitatory feedback that in turn drives sufficient changes in spike features.

To test whether recurrent excitation could restore bursting, we first increased *g*_*SPK*_ or *g*_*AHP*_ until isolated neurons spiked tonically (SI Appendix, Fig. S3). Then, to test if network interactions can lead to spike shape dynamics capable of transitioning individual neurons and the network from tonic spiking into bursting, we constructed a network of 100 identical neurons (tonically spiking in isolation) with all-to-all connectivity. This idealized network model was deliberately constructed to isolate the role of recurrent feedback while minimizing confounds from other factors. In the network, each neuron receives a fixed tonic drive plus a changing contribution from the other neurons (*g*_Syn_ = *g*_Tonic_ + *g*_rec_). Each incoming spike produces an immediate jump in *g*_rec_ that then decays exponentially, with the size of the jump set by the weight of that connection (*W*_*i,j*_ for a spike from neuron *j* to neuron *i*, see Materials and Methods). To vary the strength of recurrent feedback, we scaled the synaptic weights together while holding tonic drive fixed.

We found that with weak synaptic coupling, the network generates a low amplitude rhythm with individual neurons firing synchronized clusters of low frequency spikes (2-5 spikes/oscillation) (Fig. 4A1 & A2, top traces). These low frequency spikes arise as trajectories pass near the lower knee and the nearby homoclinic point and associated homoclinic orbit, as at the onset of tonic spiking in Fig. 2E(i). Through changes in *h*_*NaP*_ and in either *h*_2*SPK*_ or *h*_*AHP*_, the trajectories make excursions back and forth between passage near that orbit (slow spike generation) and brief returns to the silent phase (long inter-spike intervals).

**Figure 4.**
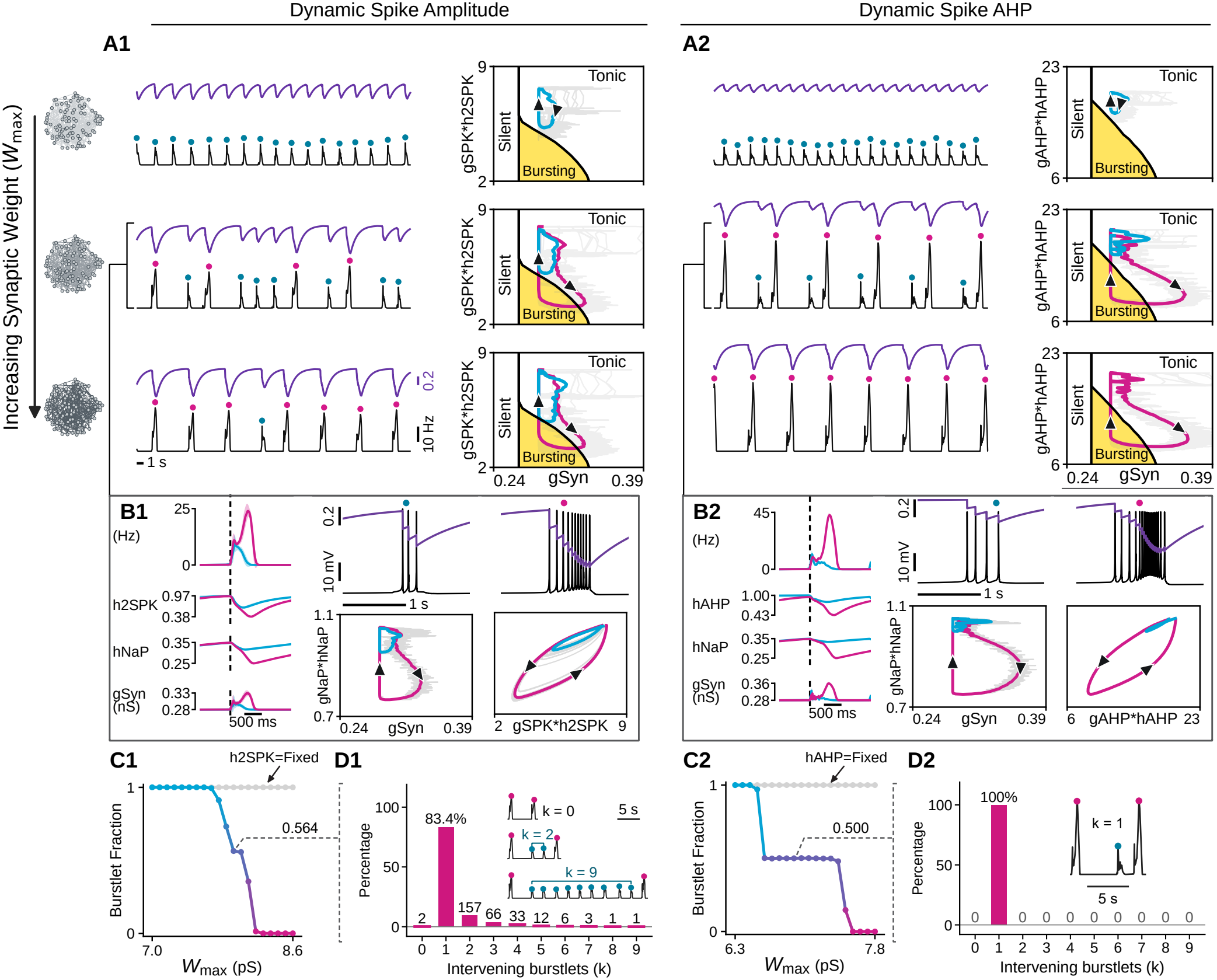
Recurrent excitation drives low- (burstlets) and high-amplitude (bursts) network oscillations via spike shape dynamics. **A1–A2** Network activity as synaptic weights increase with *N* = 100 identical neurons. With dynamic spike height (left) or AHP (right), weak coupling produces burstlets (cyan dots, top), intermediate coupling produces a mixture of burstlets and bursts (middle), and strong coupling produces mostly or exclusively bursts (magenta dots, bottom). Right insets show network-average trajectories for the marked cycles, using the same colors. Only burst trajectories cross into the bursting region. **B1–B2** (Left) Cycle-triggered averages of population activity, gating variables, and synaptic conductance for burstlets and bursts. (Top right) Example voltage traces from a single neuron during a burstlet (cyan dot, left) and a burst (magenta dot, right). (Bottom right) Phase-plane projections with representative burstlet and burst cycles highlighted. **C1–C2** Burstlet fraction (burstlets divided by all events) as a function of *W*_max_, which scales all synaptic weights proportionally. Light gray curves show controls with *h*_2SPK_ = 1 or *h*_AHP_ = 1. Dashed connectors mark the weights and burstlet fractions illustrated in D. **D1–D2** Bars show the percentage of consecutive burst pairs separated by *k* burstlets (1,691 complete intervals in D1 and 188 in D2). Labels above the bars give percentages at *k* = 1 and counts elsewhere. Inset traces show examples, with bursts in magenta and intervening burstlets in cyan.

As expected, with sufficiently strong synaptic coupling (*W*_*i,j*_), the low frequency spiking transitions to high frequency spiking, generating a compressed ramping pattern that is also reflected in the histogram of integrated network activity (Fig. 4A1 & A2, bottom traces). When *W*_*i,j*_ takes on such high values, the homoclinic orbit is pushed to much lower *h*_*NaP*_, analogously to what can happen for larger *g*_*Syn*_ (Fig. 2E(ii)-(iii)). Thus, with the initial build-up of *g*_*Syn*_ following the onset of spiking, the trajectory ends up following the family of periodic orbits in the bifurcation diagram, giving rise to a burst of multiple spikes in relatively quick succession before *h*_*NaP*_ decays to a low enough level to induce burst termination.

To our surprise, with synaptic weight at an intermediate level, neurons and the network generate a mixture of low and high amplitude oscillations resembling burstlets and bursts as described by *burstlet theory* (Kam et al., 2013a) (Fig. 4A1 & A2, middle traces, and B1 & B2). The ratio of the number of low amplitude oscillations to the total number of oscillations, known as the *burstlet fraction*, decreases as the synaptic weight is increased and is dependent on spike shape dynamics (Fig. 4C1 & C2).

With dynamic spike height, the event sequence was irregular. At the illustrated synaptic weight, where the burstlet fraction was near 0.5 (Fig. 4C1), bursts were separated by one burstlet in 83.4% of intervals. Bursts occurred back to back twice, and as many as nine burstlets separated successive bursts (Fig. 4D1). In contrast, at the illustrated weight for the dynamic AHP model, one burstlet separated every pair of successive bursts (Fig. 4A2, middle trace, and D2). Comparing high and low amplitude oscillations, we observe a clear difference in the magnitude of *I*_*SPK*_ and *I*_*AHP*_ inactivation, with the low amplitude oscillations appearing to fail to move from the tonic spiking regime to the bursting regime as determined by the single cell dynamics (Fig. 4A1 & A2, right). However, in these simulations, because we have introduced synaptic interactions, the synaptic input becomes dynamic and trajectories travel in a distorted clockwise loop in the 2D space parameterized by synaptic input and 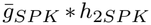 or 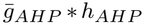, which complicates interpretation (Fig. 4A1 & A2, right). Indeed, *h*_2*SPK*_, *h*_*AHP*_, *h*_*NaP*_ and *g*_*Syn*_ all dynamically evolve during these high and low amplitude oscillations (Fig. 4B1 & B2, bottom right). The evolution of these variables traces out small- and large-diameter loops, corresponding to low- and high-amplitude oscillations, in the three-dimensional space defined by either *h*_2SPK_ or *h*_AHP_, *h*_NaP_, and *g*_Syn_. This structure is further supported by 2D projections shown in the (*g*_Syn_, *g*_SPK_ · *h*_2SPK_) or (*g*_Syn_, *g*_AHP_ · *h*_AHP_), (*g*_SPK_ · *h*_2SPK_, *g*_NaP_ · *h*_NaP_) or (*g*_AHP_ · *h*_AHP_, *g*_NaP_ · *h*_NaP_), and (*g*_Syn_, *g*_NaP_ · *h*_NaP_) planes, (Fig. 4A1 & A2, right and Fig. 4B1 & B2, bottom right).

#### The burstlet-burst transition

For the network with dynamic spike height, it is unclear from the population-level dynamics alone what determines whether a given cycle terminates as a burstlet or transitions into a full burst. The population state at cycle onset is broadly overlapping between burstlet and burst cycles (Fig. 4B1): *h*_NaP_ at onset is similar for burstlets (0.347–0.350) and bursts (0.349–0.351), and *h*_2SPK_ at onset spans a wider but overlapping range (burstlets: 0.936–0.995, *n* = 92; bursts: 0.951–0.968, *n* = 31). Moreover, these population-level measures do not clearly diverge until well into the active phase of the cycles and therefore do not provide a predictive or mechanistic explanation for the transition.

Interestingly, examining the distribution of these variables across individual neurons 100 ms after the last spike of the preceding burstlet revealed that, despite similar population averages, both *h*_NaP_ and *h*_2SPK_ exhibited less variability across neurons when the subsequent cycle was a burst (SI Appendix, Fig. S4B, C, E–G). This observation raises the possibility that differences in the distribution of neuronal states influence the assembly of the subsequent cycle.

How these differences manifest ultimately depends on the relationship between each neuron’s trajectory and the underlying bifurcation structure, both of which evolve dynamically due to synaptic coupling (via changes in *g*_Syn_) and intrinsic activity (via changes in *h*_2SPK_). Therefore, to gain deeper insight, we next tracked the temporal dynamics of the bifurcation structure in relation to each neuron’s trajectory (Fig. 5).

**Figure 5.**
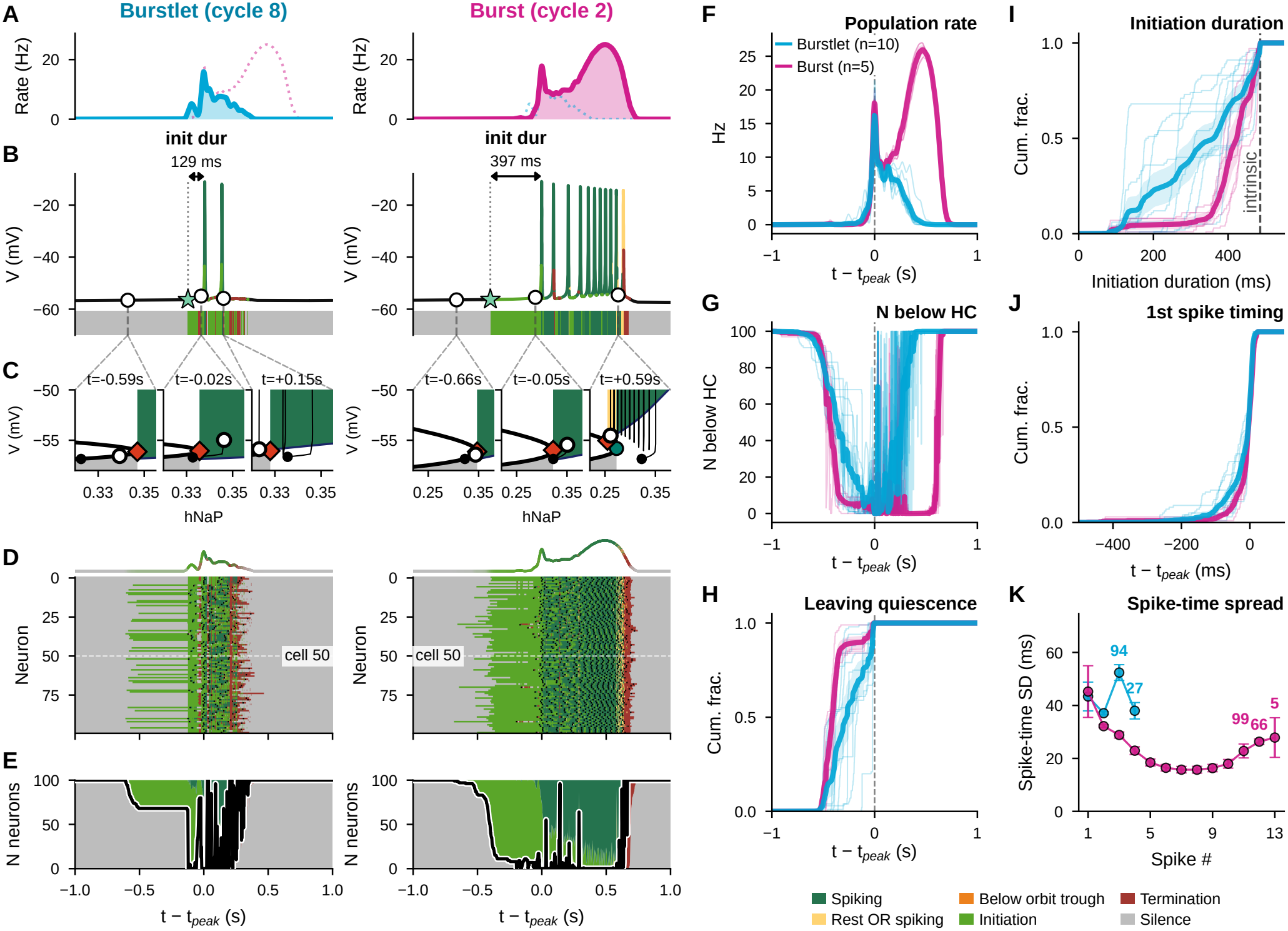
Mechanistic analysis of the burstlet-to-burst conversion with dynamic spike height via dynamic bifurcation structure. **(A)** Population firing rate and **(B)** membrane voltage of cell 50 for a representative burstlet (cyan) and burst (magenta), aligned to the first population rate peak (*t* = 0). The colors of the voltage trace and accompanying bar indicate the location of the neuron’s trajectory within the instantaneous dynamical regimes of its evolving bifurcation diagram. Colors follow the framework introduced in Figs. 2–3: gray, silence; light green, spike initiation; dark green, spiking; yellow, rest–spiking coexistence; and red, spike termination. Orange distinguishes trajectory segments below the periodic-orbit trough and above the middle equilibrium branch within the coexistence region. The same colors are used in D and E. The classification rules are detailed in the SI Appendix and illustrated in Fig. S7. The double arrow marks initiation duration, from the last departure from the lower branch (star) to the first upward crossing of *−*35 mV. White markers indicate the three time points shown in C. **(C)** Snapshots of the (*h*_NaP_, *V*) phase plane. The black trail shows the neuron’s trajectory from its starting position (black dot) to its current position (white marker). To explore how the trajectory and bifurcation structure evolve between snapshots, see the interactive supplement (Fig5_animated.html). **(D)** Raster for all 100 neurons. Each row is colored by regime, with black markers indicating spike times. **(E)** Stacked area plot showing the number of neurons in each regime over time. The black line shows the number of neurons below HC. **(F–K)** Comparison across all 15 cycles. **(F)** Population firing rate. **(G)** Number of neurons below HC. **(H)** Cumulative fraction of neurons that have left quiescence by each time point. **(I)** Cumulative fraction of spiking neurons with initiation durations at or below the indicated value. The dashed line marks the intrinsic initiation duration (486 ms). **(J)** Cumulative fraction of neurons that have fired their first spike by each time point relative to *t*_peak_. **(K)** Standard deviation of spike times across neurons for each successive spike (mean *±* SEM across cycles). Labels give the mean number of neurons reaching each spike when fewer than 100 contributed.

We first examined representative burstlet and burst cycles side by side, aligned to the first peak of the population firing rate (Fig. 5A), then projected the trajectory of a representative neuron into the (*h*_NaP_, *V*) phase plane alongside the evolving bifurcation structure (Fig. 5B,C; see also the interactive supplement, Fig5_animated.html). To classify each neuron’s dynamical state, we extended the geometric framework introduced in Figs. 2–3, tracking its trajectory relative to its instantaneous bifurcation structure. The classification distinguishes silence, spike initiation, spiking, rest–spiking coexistence, and spike termination; within the coexistence region, orange additionally identifies trajectory segments below the periodic-orbit trough and above the middle equilibrium branch. The colors are defined in the Fig. 5 caption, with detailed classification criteria provided in the SI Appendix and illustrated in Fig. S7. Note that the bifurcation structure (*V* -nullcline, family of periodic orbits *P*, and the associated LK and HC bifurcation points) and the neuron’s trajectory are all dynamically changing over the course of a cycle; see the animated/interactive supplemental figure for the clearest illustration of these dynamics. In particular, note that the black dot in each burst panel (similarly for burstlets) is at the same *h*_*NaP*_ value because it marks the fixed starting position of the example trajectory; across panels, the bifurcation diagrams themselves move relative to this stationary marker.

Extending the regime classification to all 100 neurons (Fig. 5D,E) reveals qualitative differences between the example cycles. On the burst cycle (right panels), compared to the burstlet cycle (left panels) neurons enter the initiation and spiking regimes more synchronously and appear to spend more time there before the population rhythm begins (Fig. 5D). To summarize the population-level regime dynamics, we tracked the number of neurons with *h*_NaP_ values to the left of the HC point, placing them in either the silence or spiking termination regimes—effectively a running count of how many neurons are in the inactive phase of the bifurcation diagram at each moment–which we call “*N* below HC” (Fig. 5E, black line). Comparing the burstlet and burst cycles, we see that on the latter, *N* below HC drops more abruptly from near 100 to near 0 and remains low for a longer time, consistent with more neurons simultaneously entering the active phase of the bifurcation diagram and remaining there. *N* below HC also rises more abruptly from 0 to 100 on the burst cycle, corresponding to a more synchronized cycle termination. Interestingly, the bistable regime (gold), through which trajectories pass only at burst termination, does not appear to play an important role in the emergence of burst cycles at the network level. This contrasts with the single-neuron case, where the emergence of the bistable region is essential for the transition from tonic spiking into bursting (Figs. 2–3).

To determine whether these observations hold more generally and gain more insight about them, we compared regime transition dynamics across 15 cycles (5 bursts, 10 burstlets) aligned to the first peak in the population firing rate (Fig. 5F–K). For the same analysis across 168 cycles, see SI Appendix, Fig. S5. As with the single-cycle case, on burst cycles more neurons enter the active phase of the bifurcation diagram earlier and remain there consistently; *N* below HC drops more steeply (Fig. 5G) and the cumulative fraction of neurons leaving quiescence rises earlier and more uniformly (Fig. 5H). On burstlet cycles, *N* below HC fluctuates more rapidly; these fluctuations largely reflect the HC point itself sweeping back and forth (driven by rapidly changing *g*_Syn_) across the slower-drifting neuron trajectories, indicating a less coordinated departure from quiescence on burstlet cycles. The degree of this departure coordination is reflected in the initiation duration, defined as the time between a neuron’s final departure from the lower branch and its first spike (Fig. 5I). Importantly, there is an intrinsic initiation duration of 486 ms, which reflects the time required for a neuron to depolarize from the lower branch to spike threshold (−35 mV) without the depolarizing synaptic input from spiking of other neurons. On burst cycles, initiation durations are longer and more tightly distributed than on burstlet cycles (mean ± std: 408 ± 78 ms vs 328 ± 123 ms; Cohen’s *d* = 0.77), with many neurons approaching the intrinsic value of 486 ms (dashed line). This indicates that more neurons leave the lower branch autonomously—their trajectories have recovered past the LK fold on their own—and depolarize to their spike threshold largely under their own dynamics. On burstlet cycles, a larger fraction of neurons have short initiation durations, consistent with being recruited by synaptic inputs that shift the LK fold leftward before the neuron would have departed intrinsically.

Despite these clear differences in how neurons arrive at spiking, the timing of first spikes relative to the population rate peak is remarkably similar between burst and burstlet cycles (Fig. 5J; mean first spike time: burstlet −24 ± 47 ms, burst −15 ± 49 ms relative to *t*_peak_; Cohen’s *d* = 0.19, a negligible effect size). Somewhat surprisingly, not only the mean but also the spread of the first spike timing distribution is similar across cycle types (std: 47 vs 49 ms), indicating that the tightness of initial spiking alone poorly distinguishes bursts from burstlets in these cycles. This likely reflects the fact that once a sufficient number of neurons begin spiking, the resulting synaptic input rapidly recruits the remaining neurons regardless of how primed they were, compressing the first spike timing distribution for both cycle types. This dissociation (Fig. 5K) indicates that what distinguishes burst and burstlet cycles is not initial spike “synchrony” but the fraction of neurons autonomously primed versus synaptically recruited. Extending this analysis across 168 respiratory cycles revealed that initiation duration more reliably distinguished bursts from burstlets than the dispersion of first spike times (SI Appendix, Fig. S6B). Additional measures of spike-train coordination revealed differences between burstlets and bursts that varied both temporally and with the definition of synchrony employed (SI Appendix, Fig. S6C–E). The spread in spike times does narrow more on burst cycles at subsequent spikes (SI Appendix, Fig. S6A). This enhanced coordination appears to be qualitatively similar to the “synchrony”/”percolation” described by (Kam et al., 2013a; Del Negro et al., 2018; Ashhad and Feldman, 2020; Ashhad et al., 2023), although the concurrent rise in population firing rate, in both our simulations and the experimental data underlying burstlet theory, makes it difficult to separate genuine synchronization from a compression of spike time distributions due to an increase in firing rate (see Discussion).

In the dynamic AHP network, the AHP current has recovered less at the onset of bursts than at the onset of burstlets.

Burst cycles thus begin closer to the bursting regime and require less additional inactivation to enter it (Fig. 4B2).

In summary, by comparing trajectories of neurons within population bursts and burstlets when the spike height is dynamic, we find that bursts result when many neurons are already primed to activate before the network event starts (having already left the lower branch), with less of a reliance on synaptic recruitment than for burstlets. This conclusion contrasts with the idea that bursts are specifically induced and characterized by successful synaptic recruitment. Spike timing tightens in both cycle types, with greater synchrony in bursts emerging only after the population trajectories have diverged (Fig. 5K and SI Appendix, Fig. S6A).

## DISCUSSION

Our previous work provided a potential resolution to a longstanding debate over whether respiratory rhythms arise from intrinsically bursting neurons or emerge through network interactions, demonstrating that these seemingly distinct mechanisms instead represent degenerate modes of rhythm generation arising from interdependent cellular and network properties where changes in spike shape can bias the network toward one mode or the other (Phillips and Baertsch, 2024). Here, we asked how activity-dependent spike-shape dynamics further regulate these modes and gate the transition from burstlets to full network bursts, one of the key experimental observations underlying burstlet theory (Kam et al., 2013a). We first show that activity-dependent changes in spike shape alter the underlying bifurcation structure of isolated preBötC neurons, converting tonic spiking into intrinsic ramping bursts (John et al., 2024; Abdulla et al., 2022) and regulating the conditions under which intrinsic bursting can occur (Figs. 1–3) (Phillips and Baertsch, 2024). When these same dynamics were incorporated into a homogeneous network of neurons incapable of generating bursts through their own activity alone, the network produced a mixture of low- and high-amplitude events analogous to burstlets and bursts, with their relative occurrence dependent on synaptic weight. Critically, conversion of the underlying low-amplitude burstlet-like rhythm into high-amplitude burst-like oscillations required activity-dependent spike-shape dynamics, as holding spike shape fixed eliminated all high-amplitude bursts (Fig. 4C, light grey). With dynamic spike height, the occurrence of burstlets and bursts was irregular, with the outcome of individual cycles determined by the coherence with which neurons crossed activity-dependent bifurcation boundaries rather than by spike-time synchrony itself (Fig. 5). Thus, spike shape provides a dynamic mechanism for regulating intrinsic bursting, biasing the mode of network rhythm generation, and gating the transition from burstlets to full network bursts.

Much of the debate over respiratory rhythm generation has revolved around the relative contributions of intrinsic cellular and network properties. Specifically, the debate asks whether the respiratory rhythm emerges through recurrent network interactions, as proposed by burstlet theory (Kam et al., 2013a; Del Negro et al., 2018), or is driven by a subset of neurons with specialized intrinsic bursting properties, as proposed by the pacemaker hypothesis (Butera et al., 1999a; Del Negro et al., 2002a; Peña et al., 2004). Our previous work argued that this distinction represents a false dichotomy, with respiratory rhythm generation instead existing along a continuum between these extremes and changes in spike shape biasing the network toward one mode or the other (Phillips and Baertsch, 2024). Importantly, our 2024 model reproduced both of the cellular activity phenotypes most closely associated with these competing hypotheses, pre-inspiratory spiking and intrinsic bursting respectively, while demonstrating that neither phenotype was itself required for rhythm generation. Instead, both emerged conditionally as a consequence of changes in spike shape and the resulting interactions between intrinsic cellular and network properties. However, those simulations did not investigate another defining network-level phenomenon associated with burstlet theory: the generation of low-amplitude burstlets and their transition into full network bursts.

Burstlets were first described by Kam et al. (2013a), who found that under conditions of reduced excitability the preBötC network generated a mixture of low-amplitude burstlets and high-amplitude inspiratory bursts. Burstlets occurred at regular intervals on cycles in which a full burst and inspiratory motor output would otherwise have been expected, indicating that the underlying rhythm persisted even when full burst generation failed. Importantly, both burstlet and burst cycles began with a similar low-amplitude pre-inspiratory activity ramp, with full bursts diverging only later as this activity transitioned into a high-amplitude inspiratory burst. Burstlets and pre-inspiratory activity were therefore proposed to reflect the core rhythmogenic process, whereas generation of a full burst was posited to require an additional suprathreshold recruitment or amplification step that converts the underlying rhythm into inspiratory motor output (Kam et al., 2013a; Del Negro et al., 2018; Kallurkar et al., 2019). What determines whether this pre-inspiratory activity remains a burstlet or transitions into a full burst remains unresolved. Burstlet theory attributes this transition to a threshold crossing in pre-inspiratory spike-time synchrony, inferred from increasingly correlated synaptic input among rhythmogenic neurons; once this synchrony reaches a critical level, recurrent excitation is proposed to recruit the network into a full burst (Ashhad and Feldman, 2020; Ashhad et al., 2022). An alternative mechanism proposed in our previous work instead relies on postsynaptic Ca^2+^ amplification, whereby synaptically evoked Ca^2+^ influx triggers IP3 receptor-mediated calcium-induced calcium release and activation of *I*_*CAN*_, providing the additional excitability boost required to transform a burstlet into a full network burst (Phillips and Rubin, 2022).

Our results in this work refine the proposed role of spike-time synchrony in the burstlet-to-burst transition. In the dynamic spike-height network, burstlets and bursts occurred in an irregular sequence, yet the population-level variables governing spike-height and *I*_*NaP*_ dynamics substantially overlapped at cycle onset and did not clearly diverge until network activity was well underway. Thus, unlike the dynamic-AHP network, where incomplete recovery of AHP dynamics distinguished burst from burstlet cycles at onset, the population averages of these variables alone provided no clear indicator of subsequent cycle fate. Last-spike timing in the preceding burstlet also showed substantial overlap between outcomes (SI Appendix, Fig. S4A & D). Interestingly, although the population averages of *h*_*NaP*_ and *h*_2*SPK*_ were similar following burstlets that preceded either outcome (SI Appendix, Fig. S4B & C), the variability of both inactivation variables across neurons was lower following burstlets that preceded a burst (SI Appendix, Fig. S4E–G). This suggests that differences in the coherence of neuronal dynamical states may already be present following termination of the preceding burstlet. Similarly, the timing and spread of the first spikes showed substantial overlap between burstlet and burst cycles (Fig. 5J & K). Instead, we found that cycle outcome depended on how coherently neurons progressed through their activity-dependent, dynamically shifting bifurcation structures (Fig. 5D, G–I). On burst cycles, more neurons had recovered sufficiently to leave quiescence largely through their own intrinsic dynamics, whereas burstlet cycles relied more heavily on synaptic input to recruit neurons that were not yet intrinsically ready to activate (Fig. 5H & I). Consistent with this interpretation, initiation duration more reliably distinguished cycle outcome than the dispersion of first spike times (Fig. 5I and SI Appendix, Fig. S6B). Once a sufficient number of neurons began spiking, recurrent excitation rapidly recruited the remaining population in both cases, compressing the initial spike-time distributions and potentially masking these underlying differences in neuronal state. Thus, the later narrowing of spike-time distributions observed during burst cycles (Fig. 5K and SI Appendix, Fig. S6A), consistent with burstlet theory, may accompany the development of a full burst, but our results suggest that cycle fate is determined earlier, by the coordinated evolution of neuronal dynamical state (i.e., whether neurons autonomously recover past the lower knee or instead require synaptic input to shift the lower knee and recruit them) rather than by the synchrony of the initial spikes themselves.

More generally, synchrony can be defined and quantified in numerous ways and can occur over multiple timescales. Even at the level of spike trains, different measures capture distinct aspects of neuronal coordination, including similarities in instantaneous firing rates, the temporal alignment of individual spikes, and spike coincidence (Mulansky and Kreuz, 2016). When invoking synchrony as a mechanism, it is therefore important to specify what is synchronized, over what timescale, and how concurrent changes in firing rate (Satuvuori and Kreuz, 2018) are accounted for. Applying a variety of different synchrony measures to our simulated network revealed distinct temporal dynamics of coordination across burstlet and burst cycles (SI Appendix, Fig. S6C–E), all of which showed that distinctions between burstlets and bursts only emerged after their firing rates had diverged. These findings suggest that synchronization emerges as a consequence of the transition to a burst, rather than being a causal factor specific to burst emergence.

Taken together with previous studies, the present results suggest that the burstlet-to-burst transition may be mechanistically and architecturally degenerate. In a current conceptual formulation of burstlet theory, pre-inspiratory activity progressively percolates through and coordinates the rhythmogenic population until a threshold is reached that engages a distinct pattern-generating population to produce a full burst (Kam et al., 2013b; Del Negro et al., 2018; Kallurkar et al., 2019; Ashhad and Feldman, 2020). Building on our previous *I*_*NaP*_ */I*_*CAN*_ framework (Koizumi et al., 2018; Phillips et al., 2019; Phillips and Rubin, 2019; Phillips et al., 2022), we subsequently developed an alternative biophysical implementation of the burstlet-to-burst transition, in which an *I*_*NaP*_ -dependent rhythm-generating population recruited a relatively quiescent pattern-generating population through postsynaptic Ca^2+^ amplification mediated by IP3 receptor-dependent calcium-induced calcium release and *I*_*CAN*_ activation (Phillips and Rubin, 2022). Alternating small- and large-amplitude population oscillations have also been described experimentally as mixed-mode dynamics in the preBötC (Del Negro et al., 2002b) and reproduced in computational models whose rhythm depends strongly on intrinsic bursting (Bacak et al., 2016). In contrast, the present model is closer to the conceptual percolation framework of burstlet theory: the low-amplitude rhythm does not require intrinsic bursting but instead emerges from interactions between *I*_*NaP*_-dependent cellular dynamics and recurrent excitation (Phillips and Baertsch, 2024), while both burstlets and bursts arise within a single homogeneous population. Cycle outcome is determined by how coherently neurons move through their evolving bifurcation regimes rather than by initial spike-time synchrony. Spike timing does tighten as bursts develop, consistent with the pre-inspiratory synchronization reported by Ashhad and Feldman (2020), but greater synchrony in bursts than in burstlets emerges only after the cycles have already diverged (Fig. 5K). Importantly, the coexistence of burstlets and bursts occurs at intermediate synaptic weights. Increasing synaptic weights shifts the network toward exclusively generating full bursts, whereas reducing synaptic weights shifts the network toward burstlets and ultimately eliminates full bursts (Fig. 4C). This selective loss of full bursts parallels the effect of Cd^2+^, which abolishes full bursts while leaving the underlying burstlet rhythm unchanged in frequency and amplitude (Kam et al., 2013a). Because Cd^2+^ blocks presynaptic voltage-gated Ca^2+^ channels and thereby suppresses evoked transmitter release and excitatory synaptic transmission (Tsintsadze et al., 2017), our results provide a network-level account of why full bursts are selectively lost under Cd^2+^. Thus, distinct rhythm- and pattern-generating populations are not required for the generation of burstlets and bursts, although the present results do not attempt to exclude their existence. Consistent with this flexibility, experimental estimates of the overlap between burstlet- and burst-active neuronal populations vary substantially across studies and may depend in part on network state and experimental conditions (Kam et al., 2013a; Kallurkar et al., 2019). More generally, these observations suggest that burstlets and bursts are network-level dynamical phenotypes that can arise through multiple combinations of cellular mechanisms and circuit architectures and therefore do not, on their own, uniquely identify the mechanism or neuronal architecture that generate them. The relative contributions of these mechanisms may themselves vary with network state, consistent with our previous findings on respiratory rhythm generation (Phillips and Baertsch, 2024; Chou et al., 2024; Burgraff et al., 2022) and the broader principle of mechanistic degeneracy described in other central pattern generators (Prinz et al., 2004; Morozova et al., 2022; Calabrese and Marder, 2025).

The mechanisms considered here make experimentally distinguishable predictions, although these predictions should be interpreted in the context of a degenerate and state-dependent network. The CICR mechanism (Phillips and Rubin, 2022) produces a history-dependent amplification process governed by intracellular Ca^2+^ accumulation and release, whereas the present model generates irregular sequences of burstlets and bursts without a fixed repeating pattern (Fig. 4). Existing studies demonstrate a relatively regular underlying burstlet rhythm with bursts intermingled among burstlets, although these studies did not directly quantify burstlet-to-burst transition probabilities or event-sequence statistics across network states (Kam et al., 2013a; Kallurkar et al., 2019). More quantitative characterization of these dynamics may therefore help distinguish between candidate mechanisms. The present mechanism further predicts that activity-dependent changes in spike height and AHP should influence the probability of burst recruitment (John et al., 2024; Abdulla et al., 2022). More generally, factors known to alter spike shape, including extracellular K^+^, temperature, hypoxia, and development, are predicted to alter burstlet fraction by changing how readily activity-dependent changes in the bifurcation structure support the transition into bursting and/or by biasing neurons toward intrinsic bursting (Phillips and Baertsch, 2024). Similarly, if burstlets and bursts do not require fixed rhythm- and pattern-generating populations, the neurons recruited during each event may vary with network state rather than segregating into invariant populations, consistent with evidence that the spatial extent of the inspiratory network dynamically expands and contracts with physiological and behavioral demands (Baertsch et al., 2019). Biological noise, cellular heterogeneity, synaptic variability, and differences in the circuitry retained within a slice would also be expected to increase variability in how and when individual neurons traverse their evolving bifurcation structures. Degeneracy does not make these mechanisms unfalsifiable: failure of a prediction under a defined condition argues against that mechanism in that state, and consistent failures across diverse conditions would progressively weaken its broader relevance, whereas state-specific discrepancies may instead reveal shifts among degenerate mechanisms (Calabrese and Marder, 2025; Marder, 2026). Finally, the present model omits inhibitory circuitry, the broader respiratory network, and sensory and metabolic feedback, all of which may introduce additional mechanisms or shift their relative contributions across physiological and behavioral states in the intact animal (Baertsch et al., 2025). More broadly, these results extend the interdependence of cellular and network properties from the generation of the respiratory rhythm to the transformation of individual rhythmogenic events into full network bursts and illustrate how activity-dependent cellular properties can interact with recurrent network dynamics to reconfigure the mechanisms underlying rhythmic activity in neural circuits.

## MATERIALS AND METHODS

We extended the conductance-based model of preBötzinger complex neurons described by Phillips and Baertsch (2024). Single-compartment neurons included fast sodium, delayed-rectifier potassium, persistent sodium, and leak currents, together with tonic excitatory drive. Two additional high-voltage-activated currents controlled spike amplitude and afterhyperpolarization. To introduce activity-dependent spike shape dynamics, the currents and their slow inactivation gates were defined by

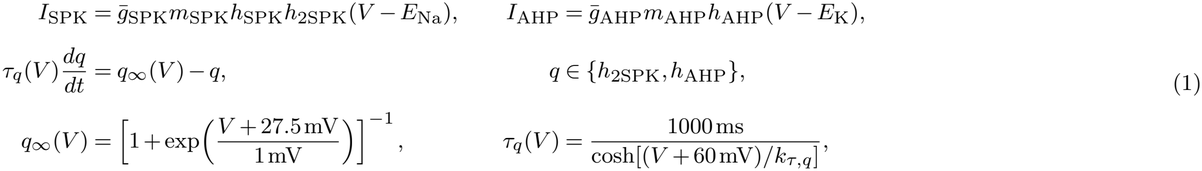

where *k*_*τ,q*_ is the voltage slope factor for the inactivation time constant. These voltage-dependent kinetics produce inactivation during spiking and recovery at hyperpolarized potentials, allowing spike amplitude or AHP depth to change with recent activity. In fixed-spike-shape controls, the corresponding slow gate was held constant. The remaining gating functions and parameter values are provided in the SI Appendix.

For isolated neurons (Figs. 1–3), the excitatory synaptic conductance consisted solely of externally imposed tonic drive (*g*_*Syn*_ = *g*_*Tonic*_), held constant or varied as indicated in the figures. For Figs. 4 and 5, the network comprised 100 neurons with identical intrinsic parameters connected all-to-all through excitatory synapses without self-connections. The excitatory conductance of neuron *i* was *g*_*Syn,i*_(*t*) = *g*_*Tonic*_ +∑_*j*≠*i*_ *W*_*i,j*_ *s*_*j*_ (*t*), where *s*_*j*_ increased by one at each spike from neuron *j* and decayed exponentially with a 5 ms time constant. Synaptic weights were *W*_*i,j*_ = *W*_max_*u*_*i,j*_, with *u*_*i,j*_ ∼ *U* (0, 1) drawn independently once per connection. We varied synaptic coupling by changing the synaptic weight parameter *W*_max_.

Fast–slow decomposition and numerical bifurcation analysis characterized how spike shape regulates intrinsic bursting. For network analyses, precomputed bifurcation structures were interpolated at each neuron’s instantaneous synaptic conductance and spike shape state, allowing cellular trajectories to be classified by their evolving dynamical regimes. Full model equations, parameters, numerical procedures, and analysis definitions are provided in the SI Appendix.

## Supporting information

Interactive Figures 1-3 and 5

## AI disclosure

OpenAI Codex (primarily GPT-6.3 Astra) was used to assist with the development and review of code for data analysis and visualization, as well as manuscript drafting, editing, and review. The authors take full responsibility for the scientific content of this work.

## Code and data availability

The C++ simulator and the Python analysis pipeline used to generate the figures, including the bifurcation continuation scripts and the precomputed lookup tables, will be made publicly available.

## ACKNOWLEDGMENTS

RSP received support from the National Institute on Drug Abuse of the National Institutes of Health under award K01DA058543. JER acknowledges support from US National Science Foundation award DMS2424684.

