## Supplementary material for "How activity-dependent spike shape dynamics gate the burstlet-to-burst transition in breathing rhythms": SI Appendix

**Corresponding author:** Ryan S. Phillips
Ryan.Phillips@seattlechildrens.org


This appendix provides the model equations, parameters, numerical methods, and additional mathematical analysis supporting the main manuscript, together with supplementary figures. The mathematical analysis develops the fast–slow framework used to interpret how spike shape regulates intrinsic bursting and transitions between neuronal activity patterns. Accompanying interactive supplements allow readers to explore neuronal trajectories and their evolving bifurcation structures. Figure references without an S prefix refer to the main manuscript.

**This PDF file includes:**


- Supplementary Materials and Methods (p. 2)
- Supporting Mathematical Analysis (p. 7)
- Table S1: Ionic channel parameters (p. 4)
- Table S2: Classification rules for instantaneous neuronal dynamical states (p. 6)
- Supplementary Figures S1–S7 (p. 9)
- Descriptions of the interactive supplements (p. 16)
- SI References (p. 16)


**Online interactive supplements:**

- Figures 1–2: `fig1_fig2_interactive.html`
- Figure 3: `fig3_interactive.html`
- Figure 5: `Fig5_animated.html`

### Supplementary Materials and Methods

The model neurons used in this study extend those described in [1]; for completeness, the equations and parameters are summarized here, with the addition of slow inactivation dynamics for $I_{SPK}$ and $I_{AHP}$ that enable activity-dependent spike-shape modulation.

#### Neuron Model

Each preBötC neuron is modeled as a single compartment with Hodgkin–Huxley-style conductances. The membrane potential is governed by

$$C\frac{dV}{dt} = -I_{Na} - I_K - I_{SPK} - I_{AHP} - I_{NaP} - I_{Leak} - I_{Syn}, \tag{S1}$$

where $C = 36\,pF$ is the membrane capacitance and each $I_i$ denotes a transmembrane current: the spike-generating fast $Na^+$ and delayed-rectifier $K^+$ currents ($I_{Na}$, $I_K$); the high-voltage-activated currents $I_{SPK}$ and $I_{AHP}$ that selectively augment spike amplitude and after-hyperpolarization (AHP), respectively; the persistent $Na^+$ current ($I_{NaP}$); the $K^+$-dominated leak current ($I_{Leak}$); and the total excitatory synaptic current ($I_{Syn}$), which combines tonic drive from outside the preBötC with recurrent excitation. The currents are defined as

$$I_{Na} = g_{Na} \cdot m_{Na}^3 \cdot h_{Na} \cdot (V - E_{Na}), \tag{S2}$$

$$I_K = g_K \cdot m_K^4 \cdot (V - E_K), \tag{S3}$$

$$I_{SPK} = g_{SPK} \cdot m_{SPK} \cdot h_{SPK} \cdot h_{2SPK} \cdot (V - E_{Na}), \tag{S4}$$

$$I_{AHP} = g_{AHP} \cdot m_{AHP} \cdot h_{AHP} \cdot (V - E_K), \tag{S5}$$

$$I_{NaP} = g_{NaP} \cdot m_{NaP} \cdot h_{NaP} \cdot (V - E_{Na}), \tag{S6}$$

$$I_{Leak} = g_{Leak} \cdot (V - E_{Leak}), \tag{S7}$$

$$I_{Syn} = g_{Syn} \cdot (V - E_{Syn}). \tag{S8}$$

Here each $g_i$ other than $g_{Syn}$ is a maximal conductance, $E_i$ a reversal potential, and $m_i$, $h_i$ are activation and inactivation gating variables. The synaptic conductance $g_{Syn}$ is dynamic and is defined below (Eq. S15). All conductance and reversal-potential values appear in Table S1.

Activation ($m_i$) and inactivation ($h_i$) gates obey

$$\tau_X(V) \cdot \frac{dX}{dt} = X_\infty(V) - X, \qquad X \in \{m, h, h_2\}, \tag{S9}$$

where the steady-state activation/inactivation and voltage-dependent time constants take the forms

$$X_\infty(V) = \frac{1}{1 + \exp(-(V - X_{1/2})/k_X)}, \tag{S10}$$

$$\tau_X(V) = \tau_{max}^X / \cosh\left((V - \tau_{1/2}^X)/k_\tau^X\right) \tag{S11}$$

for $I_{Na}$, $I_{NaP}$, $I_{SPK}$, and $I_{AHP}$, with the values of the constants $X_{1/2}$, $k_X$, $\tau_{max}^X$, $\tau_{1/2}^X$, and $k_\tau^X$ listed in Table S1. For $I_K$, the activation steady state and time constant follow the standard rate-constant formulation

$$m_\infty^K(V) = \frac{\alpha_\infty(V)}{\alpha_\infty(V) + \beta_\infty(V)}, \qquad \tau_m^K(V) = \frac{1}{\alpha_\infty(V) + \beta_\infty(V)}, \tag{S12}$$

$$\alpha_\infty(V) = A_\alpha \cdot (V + B_\alpha) / \left[1 - \exp(-(V + B_\alpha)/k_\alpha)\right], \tag{S13}$$

$$\beta_\infty(V) = A_\beta \cdot \exp(-(V + B_\beta)/k_\beta), \tag{S14}$$

with parameters in Table S1.

Relative to [1], slow inactivation gates were introduced for $I_{SPK}$ and $I_{AHP}$: $h_{2SPK}$ in Eq. S4 and $h_{AHP}$ in Eq. S5, both evolving on the timescale of seconds ($\tau_{max} = 1000\,ms$; see Table S1). When these slow gates are dynamic, activity-dependent inactivation progressively reduces spike amplitude (via $h_{2SPK}$) or AHP depth (via $h_{AHP}$) over successive spikes. To eliminate spike-shape dynamics in control simulations (“fixed spike shape”), the slow gate is held at a constant value ($h_{2SPK} = 1$ or $h_{AHP} = 1$ for fully available); intermediate values are used to illustrate the effect of specific spike-shape parameters in single-neuron analyses.

#### Synaptic dynamics

The total synaptic conductance for the $i^{th}$ neuron is

$$(g_{Syn})_i = g_{Tonic} + \sum_{j \neq i;\, n} W_{i,j} \cdot C_{i,j} \cdot H(t - t_{j,n}) \cdot \exp(-(t - t_{j,n})/\tau_{Syn}), \tag{S15}$$

where $g_{Tonic}$ represents strength of tonic, excitatory synaptic drive from outside of the preBötC, $W_{i,j}$ is the weight of the synapse from neuron $j$ to neuron $i$; $C_{i,j}$ is a connectivity matrix element (1 if neuron $j$ projects to $i$, 0 otherwise); $H(\cdot)$ is the Heaviside step function; $t_{j,n}$ is the time at which the $n^{th}$ action potential of neuron $j$ reaches neuron $i$; and $\tau_{Syn} = 5\,ms$. Short-term synaptic depression was not included in any of the simulations reported here.

#### Network construction

For the network results in Figs. 4–5, we use $N = 100$ identical neurons connected all-to-all ($C_{i,j} = 1$ for all $i \neq j$). Synaptic weights were drawn from a uniform distribution, $W_{i,j} \sim W_{\max}\, U(0, 1)$, with one independent draw per connection held fixed as $W_{\max}$ varied. The tonic excitatory drive was fixed at $g_{Tonic} = 0.285$ nS for network simulations. These choices deliberately simplified architecture and were useful to isolate and investigate the ability of recurrent excitation to drive spike-shape dynamics.

#### Fast–slow decomposition and bifurcation analysis

To understand how spike-shape parameters regulate bursting, we used fast–slow decomposition analysis [2], a geometric approach that exploits the disparity between the fast spike-generating currents and the slow inactivation dynamics of $I_{NaP}$, $I_{SPK}$, and $I_{AHP}$. The bifurcation diagrams in Figs. 2–3 were computed using XPPAUT [3], with $h_{NaP}$ as the primary bifurcation parameter and $g_{Syn}$, $h_{2SPK}/h_{AHP}$, or $g_{SPK}/g_{AHP}$ varied as indicated in the figure captions. For the network analyses in Fig. 5, $g_{Syn}(t)$ and $h_{2SPK}(t)$ evolve continuously and independently for each neuron, requiring the bifurcation structure to be evaluated at each neuron’s instantaneous parameter values. The $V$-nullcline and the lower fold $LK$ were computed analytically by setting $dV/dt = 0$ and solving for $h_{NaP}(V)$. The periodic orbit family $\mathcal{P}$ and the homoclinic point $HC$ cannot be obtained in closed form; for each point on a grid of $(g_{Syn}, h_{2SPK})$ values, a single-neuron simulation swept $h_{NaP}$ through the spiking regime, reconstructing $\mathcal{P}$ from per-spike voltage extrema and recording $h_{NaP,HC}$ as the value at which spiking terminated. $\mathcal{P}$ and $h_{NaP,HC}$ for each neuron’s instantaneous $(g_{Syn}, h_{2SPK})$ were obtained by interpolation of the precomputed grid.

Table S1: Ionic Channel Parameters.

| Channel | Parameters | | |
|---|---|---|---|
| $I_{Na}$ | $g_{Na} = 150\,nS$ | | |
| | $E_{Na} = 26.54 \cdot \ln(Na_{out}/Na_{in}) \approx 55.188\,mV$ | | |
| | $Na_{out} = 120\,mM$ | $Na_{in} = 15\,mM$ | |
| | $m_{1/2} = -43.8\,mV$ | $k_m = 6.0\,mV$ | |
| | $\tau^m_{max} = 0.25\,ms$ | $\tau^m_{1/2} = -43.8\,mV$ | $k^m_\tau = 14.0\,mV$ |
| | $h_{1/2} = -67.5\,mV$ | $k_h = -11.8\,mV$ | |
| | $\tau^h_{max} = 8.46\,ms$ | $\tau^h_{1/2} = -67.5\,mV$ | $k^h_\tau = 12.8\,mV$ |
| $I_K$ | $g_K = 220\,nS$ | | |
| | $E_K = 26.54 \cdot \ln(K_{bath}/K_{in}) \approx -69.83\,mV$ | | |
| | $K_{bath} = 9\,mM$ | $K_{in} = 125\,mM$ | |
| | $A_\alpha = 0.011$ | $B_\alpha = 44.0\,mV$ | $k_\alpha = 5.0\,mV$ |
| | $A_\beta = 0.17$ | $B_\beta = 49.0\,mV$ | $k_\beta = 40.0\,mV$ |
| $I_{SPK}$ | $g_{SPK}$ = Variable | | |
| | $m_{1/2} = -27.5\,mV$ | $k_m = 1\,mV$ | $\tau_m = 0.5\,ms$ |
| | $h_{1/2} = -27.5\,mV$ | $k_h = -1\,mV$ | $\tau_h = 5\,ms$ |
| | $h_{2,1/2} = -27.5\,mV$ | $k_{h_2} = -1\,mV$ | |
| | $\tau^{h_2}_{max} = 1000\,ms$ | $\tau^{h_2}_{1/2} = -60\,mV$ | $k^{h_2}_\tau = 8.5119\,mV$ |
| $I_{AHP}$ | $g_{AHP}$ = Variable | | |
| | $m_{1/2} = -27.5\,mV$ | $k_m = 1\,mV$ | $\tau_m = 5\,ms$ |
| | $h_{1/2} = -27.5\,mV$ | $k_h = -1\,mV$ | |
| | $\tau^h_{max} = 1000\,ms$ | $\tau^h_{1/2} = -60\,mV$ | $k^h_\tau = 8.43\,mV$ |
| $I_{NaP}$ | $g_{NaP}$ = Variable | | |
| | $m_{1/2} = -47.1\,mV$ | $k_m = 3.1\,mV$ | |
| | $\tau^m_{max} = 1.0\,ms$ | $\tau^m_{1/2} = -47.1\,mV$ | $k^m_\tau = 6.2\,mV$ |
| | $h_{1/2} = -60.0\,mV$ | $k_h = -9.0\,mV$ | |
| | $\tau^h_{max} = 5000\,ms$ | $\tau^h_{1/2} = -60.0\,mV$ | $k^h_\tau = 9.0\,mV$ |
| $I_{Leak}$ | $g_{Leak}$ = Variable | | |
| | $E_{Leak} = -26.54 \cdot \ln\left[\dfrac{P_{Na} \cdot Na_{in} + P_K \cdot K_{in}}{P_{Na} \cdot Na_{out} + P_K \cdot K_{Bath}}\right] \approx -62.59\,mV$ | | |
| | $P_{Na} = 1$ | $P_K = 42$ | |
| $I_{Syn}$ | $g_{Syn}$ = Dynamic (Eq. S15) | $E_{Syn} = -10.0\,mV$ | |
| | $g_{Tonic}$ = Variable | $\tau_{Syn} = 5.0\,ms$ | |

The geometric interpretation of these calculations, including the distinction between spiking associated with HC-to-SNIC transitions versus tonic spiking sustained by balanced slow drift, is developed in Supporting Mathematical Analysis.

#### Data analysis and definitions

Simulation outputs were post-processed in Python 3.12 using NumPy, SciPy, and Matplotlib. An action potential was defined as the membrane potential crossing $-35\,mV$ from below. Population firing rates were calculated from spike counts normalized by neuron number and time, using temporal binning or Gaussian smoothing. Network cycles were classified as burstlets or bursts using thresholds on population activity or the associated slow-inactivation excursion, depending on the analysis. These measures capture the distinction between low-activity events and events with stronger firing and more pronounced spike-shape inactivation. Burst-cycle and burstlet-cycle distributions were compared using Cohen's $d$ as a standardized effect size. To distinguish between different forms of spike-train coordination, we quantified similarities in instantaneous firing rates (ISI-distance), spike timing (rate-independent SPIKE-distance), and spike coincidence (SPIKE-Synchronization) using PySpike [4] (Fig. S6C–E). For each cycle, time-resolved measures were averaged across all 4,950 neuron pairs and aligned to the first population firing rate peak. For SPIKE-Synchronization, coincidence scores were interpolated only between spikes within the same population event. Neuronal trajectories were classified relative to the instantaneous bifurcation structure using the rules detailed below and illustrated in Fig. S7. Spike initiation additionally depends on trajectory history and denotes an interval along the trajectory rather than a separate dynamical regime. This classification underlies the trajectory colors in Figs. 2, 3, and 5 and the regime-colored rasters and population-level metrics in Fig. 5.

#### Classification of instantaneous neuronal dynamical states

We classified neuronal trajectories at each time point by their position relative to the instantaneous fast subsystem bifurcation structure at the neuron's instantaneous synaptic conductance and spike-shape state ($h_{2SPK}$ or $h_{AHP}$). The lower knee (LK) marks the fold where the lower and middle equilibrium branches meet, and the homoclinic point (HC) or SNIC point (SNIC) marks termination of the periodic-orbit family ($\mathcal{P}$) on the middle, saddle-equilibrium branch. These landmarks, together with the equilibrium branches and periodic orbits, define the geometric classification summarized in Table S2 and illustrated in Fig. S7. Spike initiation additionally depends on the trajectory's history: after departure from silence, the initiation label applies until the first upward crossing of $-35$ mV. Thus, initiation denotes an interval along a trajectory rather than a separate dynamical regime demarcated by a unique trajectory position relative to the bifurcation structure.

Table S2: Classification rules for instantaneous neuronal dynamical states.

| **Classification** | **Color** | **Assignment rule** |
| --- | --- | --- |
| **Silence** (Fig. S7A) | Gray in bars/rasters; black on voltage traces | Below and to the left of LK: $V < V_{LK}$ and $h_{NaP} < h_{NaP,LK}$, with the trajectory lying to the left of, on, or within a tolerance of 0.002 in $h_{NaP}$ to the right of the lower equilibrium branch at the same voltage. |
| **Spike initiation** (Fig. S7F) | Light green | The geometric initiation label applies to points at or to the right of LK ($h_{NaP} \geq h_{NaP,LK}$) and below the periodic orbit trough. When entered from silence, this label is extended until the first upward $-35\ mV$ crossing or a return to silence. A subthreshold transition directly from silence (to the left of LK) into the spiking region receives the same extension. Interspike troughs entered from another active region do not receive this extension. |
| **Spiking** (Fig. S7B) | Dark green | At or to the right of LK and at or above the periodic orbit trough, except during the initiation interval described above. |
| **Rest–spiking coexistence** (Fig. S7C) | Yellow | The yellow region in panel C lies between HC and LK, within the envelope of the family of periodic orbits. The region below the periodic-orbit trough is distinguished separately (orange). |
| **Below the orbit trough within coexistence** (Fig. S7D) | Orange | The portion of the coexistence region below the periodic orbit trough and above the middle equilibrium branch, wherever a trough value is defined. This is a geometric subdivision, not a separate attractor. |
| **Spike termination** (Fig. S7E) | Red | Remaining trajectory segments outside the classifications above. Non-silent segments to the left of HC ($h_{NaP} < h_{NaP,HC}$) receive this label. |

Bifurcation structures were obtained from precomputed parameter maps by interpolation. Where the sampled periodic orbit trough began to the right of LK, a quadratic fit to its initial points extended the classification boundary back to LK.

#### Integration methods

Simulations were run on a Linux workstation using a custom C++ simulator compiled with g++ 13.3.0, with voltage updated by forward Euler and gating variables by exponential relaxation, using a fixed time step of $\Delta t = 0.025\,ms$. Spike times, single-cell state traces (sampled every $0.1\,ms$), and population summaries (sampled every $50\,ms$) were written to separate output files for downstream analysis.

#### Code and data availability

The C++ simulator and the Python analysis pipeline used to generate the figures, including the bifurcation continuation scripts and the precomputed lookup tables, will be made publicly available.

### Supporting Mathematical Analysis

#### Spike shape and the bifurcation structure underlying intrinsic bursting

This section develops the geometric interpretation underlying main Fig. 2 and the corresponding AHP analysis in Fig. S1. The equations and numerical procedures are given in Supplementary Materials and Methods. Here, we explain how the fast subsystem equilibria and periodic orbits, together with slow persistent sodium inactivation, account for the activity transitions in main Fig. 1. The analysis extends the spike-shape framework of [1] by distinguishing the mechanisms of spike initiation, burst termination, and sustained tonic spiking.

##### Fast–slow decomposition and geometric structures

For the fixed spike-shape analyses, $h_{2SPK}$ and $h_{AHP}$ are held constant and recurrent synaptic input is absent. The slow variable is the inactivation gate of persistent sodium current, $h_{NaP}$. The fast variables and the slow variable $h_{NaP}$ obey:

$$C\frac{dV}{dt} = -I_{Na} - I_K - I_{SPK} - I_{AHP} - I_{NaP} - I_{Leak} - I_{Syn}, \tag{S16}$$

$$\tau_x(V)\frac{dx}{dt} = x_\infty(V) - x, \qquad x \in \{m_{Na}, h_{Na}, m_K, m_{NaP}, m_{SPK}, h_{SPK}, m_{AHP}\}, \tag{S17}$$

$$\tau_{h_{NaP}}(V)\frac{dh_{NaP}}{dt} = h_{NaP,\infty}(V) - h_{NaP}. \tag{S18}$$

The currents and gate kinetics are defined above. The timescale of $h_{NaP}$ is much longer than those of the fast gates, allowing $h_{NaP}$ to be treated as a parameter when analyzing the fast subsystem comprising the other variables.

For each fixed $h_{NaP}$, setting all fast derivatives to zero gives the fast subsystem equilibria. Their union forms the critical manifold, $\mathcal{M}_0$, the projection of which is shown in the $(h_{NaP}, V)$ plane. Linearization of the fast subsystem determines equilibrium stability and identifies changes in stability as $h_{NaP}$ varies. The fast subsystem also supports a family of periodic orbits, $\mathcal{P}$, corresponding to spike emission and represented in bifurcation diagrams by their voltage minima and maxima. Stable equilibria and periodic orbits can coexist at the same $h_{NaP}$, so the state approached by a trajectory also depends on its location in the full state space.

The $h_{NaP}$-nullcline specifies where slow inactivation and recovery balance instantaneously. Below this nullcline, $h_{NaP}$ increases; above it, $h_{NaP}$ decreases. On an attracting fast subsystem equilibrium branch, this slow drift can carry the trajectory toward a full-system resting state or toward a fold, where the branch ends. Near the lower fold (LK), the trajectory leaves the lower silent branch and can enter the spiking regime. During spiking, the direction of slow evolution depends on the accumulated change in $h_{NaP}$ over a complete spike, rather than on the position of the voltage minimum alone. These geometric descriptions approximate the full dynamics; transitions need not occur exactly at the fast subsystem bifurcation points.

##### Slow drift and intrinsic bursting

The reference bursting case in main Fig. 2D illustrates how the slow gate links silent and active phases. LK and the homoclinic termination point (HC) of $\mathcal{P}$ delimit a range in which a silent equilibrium and sustained spiking coexist. During silence, the lower attracting branch lies below the $h_{NaP}$-nullcline, so recovery increases $h_{NaP}$ until the trajectory leaves the branch near LK and begins spiking. During the active phase, inactivation dominates on average and $h_{NaP}$ decreases.

A spike may pass through regions of both increasing and decreasing $h_{NaP}$. Bursting therefore requires that the net decrease continue until the trajectory approaches HC, where the periodic orbit family terminates and spiking ends. The trajectory returns to the silent branch, recovery resumes, and the cycle repeats. If recovery and inactivation instead balance over a spike before HC is reached, then the trajectory can remain near a periodic orbit and sustain tonic spiking. Thus, rest–spiking bistability alone does not guarantee bursting: the slow dynamics must carry the trajectory through both initiation and termination.

##### Transitions from silence to tonic spiking

Main Fig. 2E(i) and (iv) illustrate two ways in which increasing tonic drive can produce tonic spiking. At large spike-height conductance, low drive supports a stable resting state where the lower equilibrium branch intersects the $h_{NaP}$-nullcline. Increasing drive eliminates the intersection with the $h_{NaP}$-nullcline and shifts the initiation boundary toward lower $h_{NaP}$. At the higher-drive condition illustrated, LK and HC meet in a saddle-node on an invariant circle (SNIC) bifurcation. Near this configuration, the trajectory can spend a long time near the lower fold between successive spikes, allowing firing to begin at arbitrarily low rates (class I excitability).

At reduced spike height conductance, increasing drive also eliminates the resting state, but LK and HC remain separated. After spike initiation, slow recovery and inactivation of $I_{NaP}$ reach a balance over each spike, stabilizing $h_{NaP}$ during sustained spiking before the trajectory reaches HC. Without HC nearby, firing begins at a nonzero rate (class II excitability). Over a range of drive, rest and tonic spiking coexist, explaining why decreasing drive does not immediately reverse the onset of spiking in main Fig. 1.

##### Transitions from bursting to tonic spiking

The two bursting-to-tonic transitions in main Fig. 2E(ii) and (iii) likewise have different geometric explanations. In case (ii), increasing drive brings HC toward LK until the periodic orbit family terminates at a SNIC. The $h_{NaP}$ interval supporting separate quiescence and termination shrinks. In this case, the number of spikes per burst progressively decreases. Near the transition, the trajectory can make a brief slow excursion near the lower branch between successive spikes; this single-spike limit of bursting is a tonic spiking regime that can produce long interspike intervals.

In case (iii), the periodic orbit family continues to terminate at HC, but the net slow drift reaches balance before the trajectory arrives there. The trajectory remains in the spiking regime, so a burst fails to terminate. This mechanism also explains sustained tonic spiking following the abrupt onset in case (iv). It differs from the HC-to-SNIC mechanism because persistent spiking arises from the balance in the slow dynamics, while the fast subsystem rest–spiking bistability remains available.

##### Corresponding effects of AHP depth

Changing AHP conductance produces qualitatively equivalent transitions through the mechanisms above (Fig. S1), although the voltage extrema of $\mathcal{P}$ differ because the two currents affect different features of the action potential. Both currents activate primarily during spikes, leaving the low-voltage branches effectively unchanged across the conductance ranges examined. This explains the unchanged threshold for the onset of activity in main Fig. 1, despite changes in bursting range and spiking onset class. The interactive supplement to main Figs. 1–2 (`fig1_fig2_interactive.html`) allows these mechanisms to be explored for both spike height and AHP modulation.

### Supplementary Figures

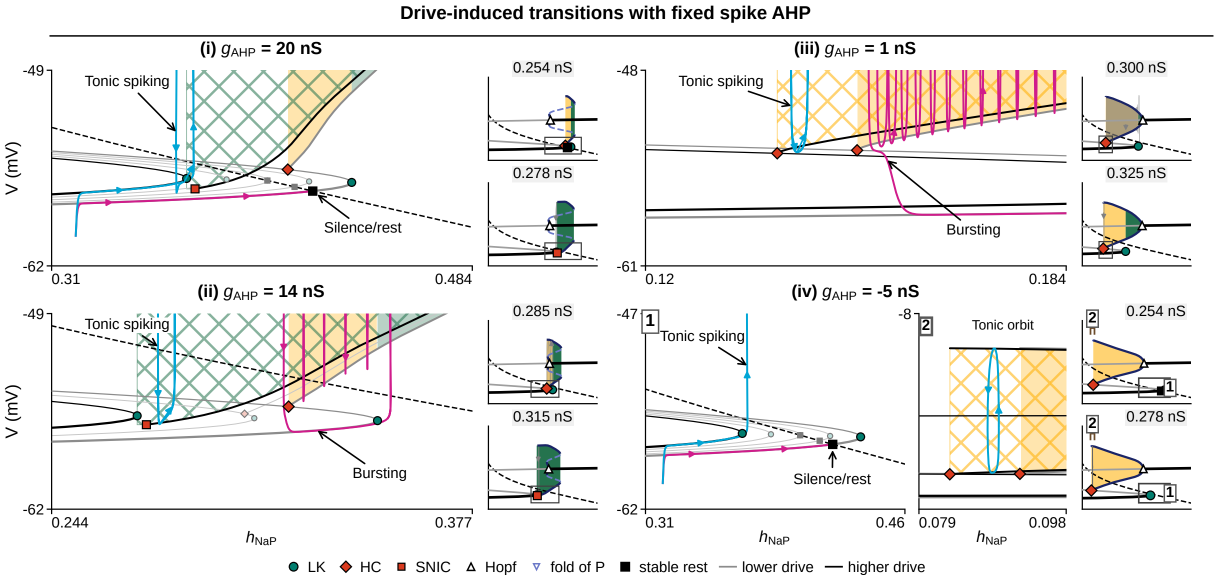


Figure S1: **AHP depth produces qualitatively equivalent changes in activity and bifurcation structure.** Examples i–iv correspond to the AHP cases in main Fig. 1B and parallel the spike height examples in main Fig. 2E. Increasing tonic drive takes the neuron from rest to tonic spiking in i and iv, and from bursting to tonic spiking in ii and iii. In each example, the small panels at right show the full diagrams at lower drive (top) and higher drive (bottom). The larger plots overlay the boxed regions to show how the bifurcation structure and the neuron's trajectory change with drive. Gray curves, solid yellow (rest or spiking) or dark green (spiking) shading, and magenta trajectories indicate lower drive. Black curves, crosshatching in the same colors, and cyan trajectories indicate higher drive. In iv, box 1 enlarges the resting branch near the knee, and box 2 enlarges the region around HC, where the tonic orbit is visible. Symbols and line conventions follow main Fig. 2.

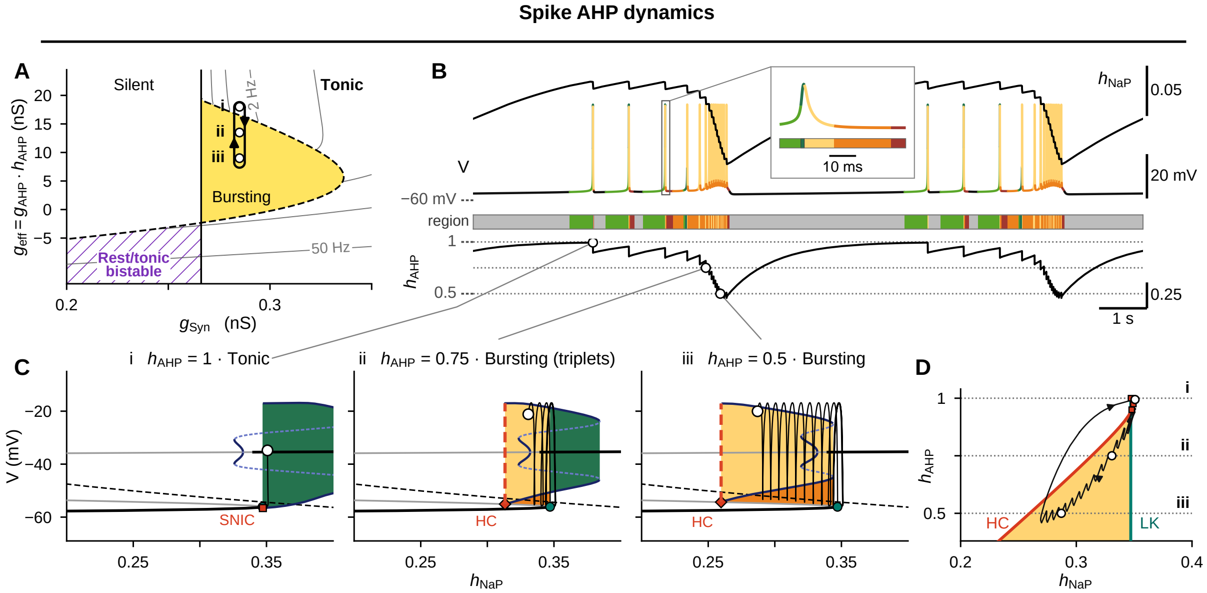


Figure S2: **Activity-dependent AHP dynamics generate intrinsic ramping bursts.** The neuron receives tonic drive $g_{Syn} = 0.285$ nS, with $\bar{g}_{AHP} = 18$ nS and $\bar{g}_{SPK} = 0$. (A) Activity map versus tonic drive and effective AHP conductance, $\bar{g}_{AHP} h_{AHP}$. (B) Voltage, $h_{NaP}$, and $h_{AHP}$ during two cycles. (C) Bifurcation snapshots (i–iii) at the marked times in the first cycle, with the trajectory overlaid. (D) One cycle in the $(h_{NaP}, h_{AHP})$ plane with LK and HC/SNIC boundaries. In the region bar, gray indicates rest, light green initiation, yellow coexistence of rest and spiking, dark green spiking, and red termination. Orange marks samples below the orbit trough and above the middle branch within the coexistence region. To distinguish spike initiation from ongoing spiking along the family of periodic orbits, light green marks the initial depolarization from the lower silent branch up to the first upward crossing of $-35$ mV. The mechanism parallels main Fig. 3, with different effects on individual spike waveforms. The accompanying interactive supplement (`fig3_interactive.html`) shows both currents and can be opened offline in a browser.

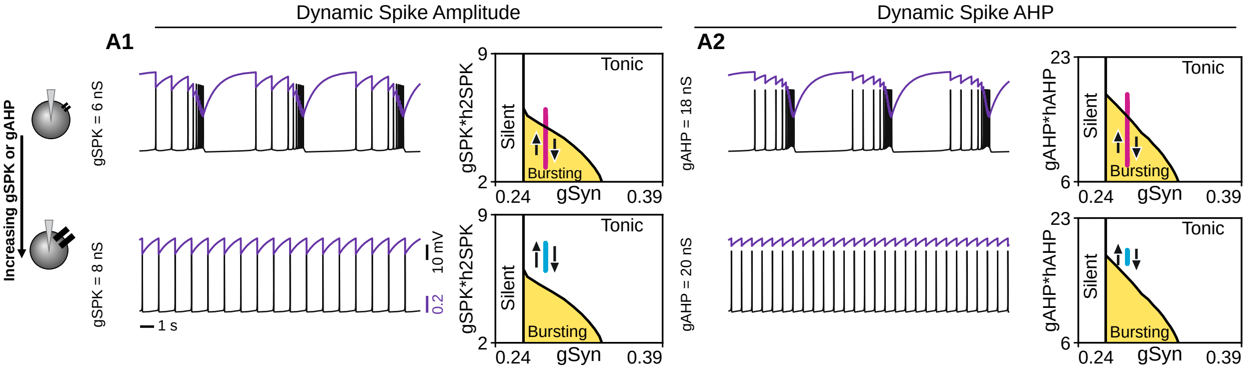


Figure S3: **Increasing spike shape conductance abolishes intrinsic ramping bursts.** Increasing $\bar{g}_{\text{SPK}}$ (A1) or $\bar{g}_{\text{AHP}}$ (A2) changes the isolated neuron's activity from ramping bursts (top) to tonic spiking (bottom). Black traces show membrane voltage. Purple traces show the slow inactivation variable $h_{2\text{SPK}}$ in A1 and $h_{\text{AHP}}$ in A2. The adjacent activity maps show the silent, bursting, and tonic spiking regimes as a function of synaptic conductance ($g_{\text{Syn}}$) and effective spike shape conductance ($\bar{g}_{\text{SPK}}h_{2\text{SPK}}$ or $\bar{g}_{\text{AHP}}h_{\text{AHP}}$), as in Fig. 1. Colored trajectories and arrows illustrate the range and direction of changes in effective conductance during activity-dependent inactivation and recovery. At lower maximal conductances, these trajectories traverse both the tonic spiking and bursting regimes (magenta). Increasing the maximal conductance confines the trajectories to the tonic spiking regime (cyan), abolishing intrinsic ramping bursts.

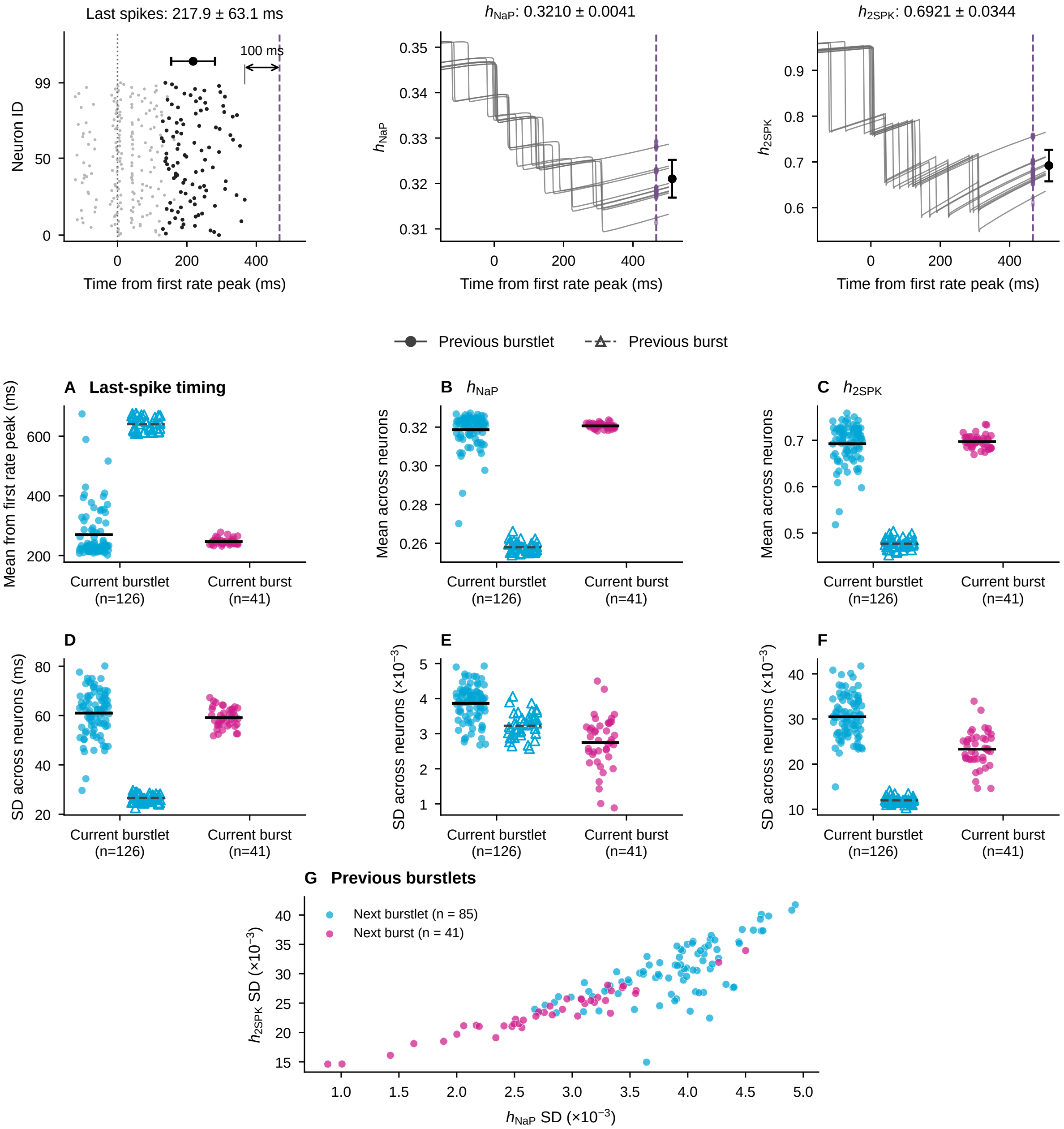


Figure S4: **Timing and gate state at the end of the preceding cycle.** The example traces mark the gate measurements 100 ms after the last network spike. (A–C) Across-neuron means of last-spike times, $h_{NaP}$, and $h_{2SPK}$ in the preceding cycle, grouped by current outcome. (D–F) Corresponding across-neuron standard deviations. (G) Joint distribution of the two gate standard deviations for preceding burstlets, grouped by whether the next cycle was a burstlet ($n = 85$) or burst ($n = 41$).

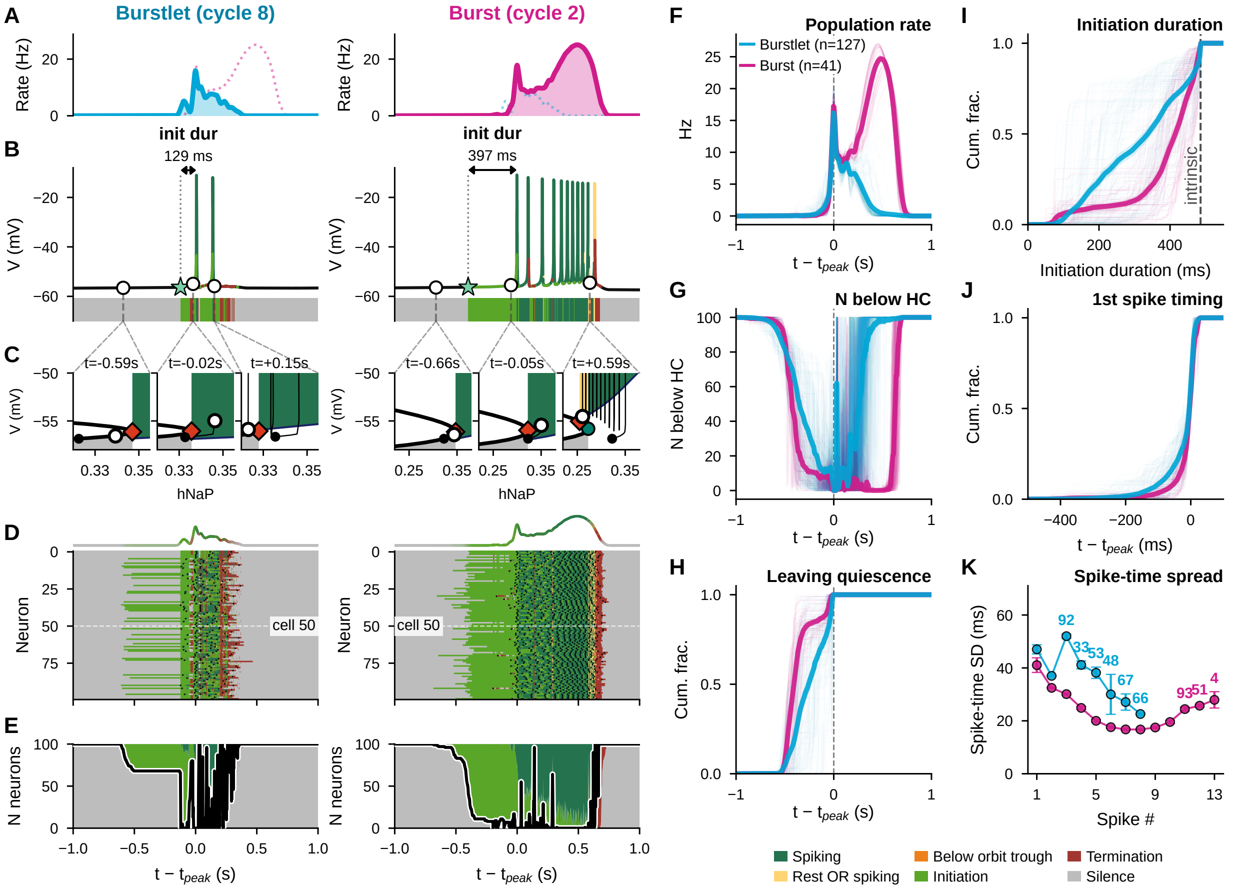


Figure S5: **Mechanistic analysis of the burstlet-to-burst conversion with dynamic spike height via dynamic bifurcation structure.** **(A–E)** The same example burstlet and burst shown in main Fig. 5. **(A)** Population firing rate and **(B)** membrane voltage of cell 50 for a representative burstlet (cyan) and burst (magenta), aligned to the first population rate peak ($t = 0$). The colors of the voltage trace and accompanying bar indicate the location of the neuron's trajectory within the instantaneous dynamical regimes of its evolving bifurcation diagram. Colors follow the framework introduced in Figs. 2–3: gray, silence; light green, spike initiation; dark green, spiking; yellow, rest–spiking coexistence; and red, spike termination. Orange distinguishes trajectory segments below the periodic-orbit trough and above the middle equilibrium branch within the coexistence region. The same colors are used in D and E. The classification rules are detailed in the SI Appendix and illustrated in Fig. S7. The double arrow marks initiation duration, from the last departure from the lower branch (star) to the first upward crossing of $-35$ mV. White markers indicate the three time points shown in C. **(C)** Snapshots of the $(h_{\mathrm{NaP}}, V)$ phase plane. The black trail shows the neuron's trajectory from its starting position (black dot) to its current position (white marker). To explore how the trajectory and bifurcation structure evolve between snapshots, see the interactive supplement (`Fig5_animated.html`). **(D)** Raster for all 100 neurons. Each row is colored by regime, with black markers indicating spike times. **(E)** Stacked area plot showing the number of neurons in each regime over time. The black line shows the number of neurons below HC. **(F–K)** Comparison across 168 cycles (127 burstlets and 41 bursts). **(F)** Population firing rate. **(G)** Number of neurons below HC. **(H)** Cumulative fraction of neurons that have left quiescence by each time point. **(I)** Cumulative fraction of spiking neurons with initiation durations at or below the indicated value. The dashed line marks the intrinsic initiation duration (486 ms). **(J)** Cumulative fraction of neurons that have fired their first spike by each time point relative to $t_{\mathrm{peak}}$. **(K)** Standard deviation of spike times across neurons for each successive spike (mean $\pm$ SEM across cycles). Labels give the mean number of neurons reaching each spike when fewer than 100 contributed.

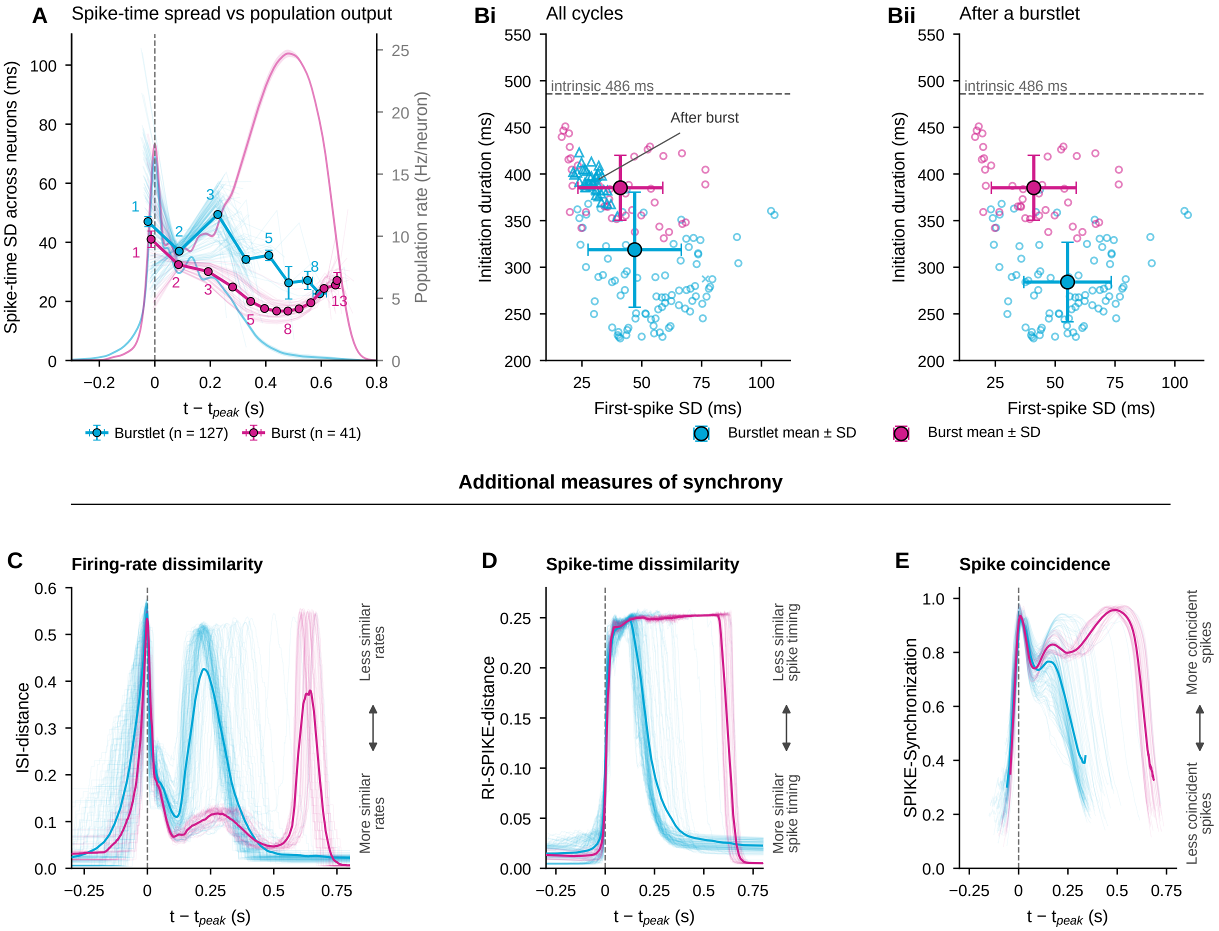


Figure S6: **Spike timing and neuronal coordination during burstlets and bursts.** Time zero ($t_{\text{peak}}$) corresponds to the first peak in population firing rate during each cycle. All panels except Bii include 127 burstlets (cyan) and 41 bursts (magenta). **(A)** For each successive spike, the standard deviation (SD) of spike times across neurons is plotted against the mean time of that spike relative to the first population firing-rate peak. Numbers indicate spike order. Thin lines represent individual cycles, and points and error bars indicate means ± SEM across cycles. Pale curves show population firing rate (right axis). This representation places the changes in spike-time dispersion shown in Fig. 5K in the context of the evolving population activity. **(Bi)** Mean initiation duration versus the SD of first-spike times across neurons for all 168 cycles. Triangles mark a preceding burst, circles a preceding burstlet, and a cross the first cycle. Note the cluster of burstlets following bursts characterized by relatively long initiation durations and low first-spike dispersion. **(Bii)** The same comparison restricted to cycles following a burstlet (85 burstlets and 41 bursts). Large symbols and error bars indicate means ± SD across cycles. The dashed horizontal line indicates the intrinsic initiation duration (486 ms). **(C–E)** Additional measures of spike-train synchrony computed using PySpike [4–6] show that the clearest differences in spike timing and coincidence between burstlets and bursts only emerge as their firing rates diverge. **(C)** ISI-distance quantifies differences in instantaneous firing rates by comparing interspike intervals. **(D)** Rate-independent SPIKE-distance quantifies differences in spike timing independently of differences in local firing rates. **(E)** SPIKE-Synchronization quantifies the fraction of coincident spikes using adaptive coincidence windows. Lower values in C and D indicate greater similarity in firing rates and spike timing, respectively, whereas higher values in E indicate greater spike coincidence. Thin lines represent individual cycles, and thick lines indicate the mean across cycles. In E, coincidence scores are interpolated only between spikes within the same population event, resulting in gaps where insufficient spike pairs are available.

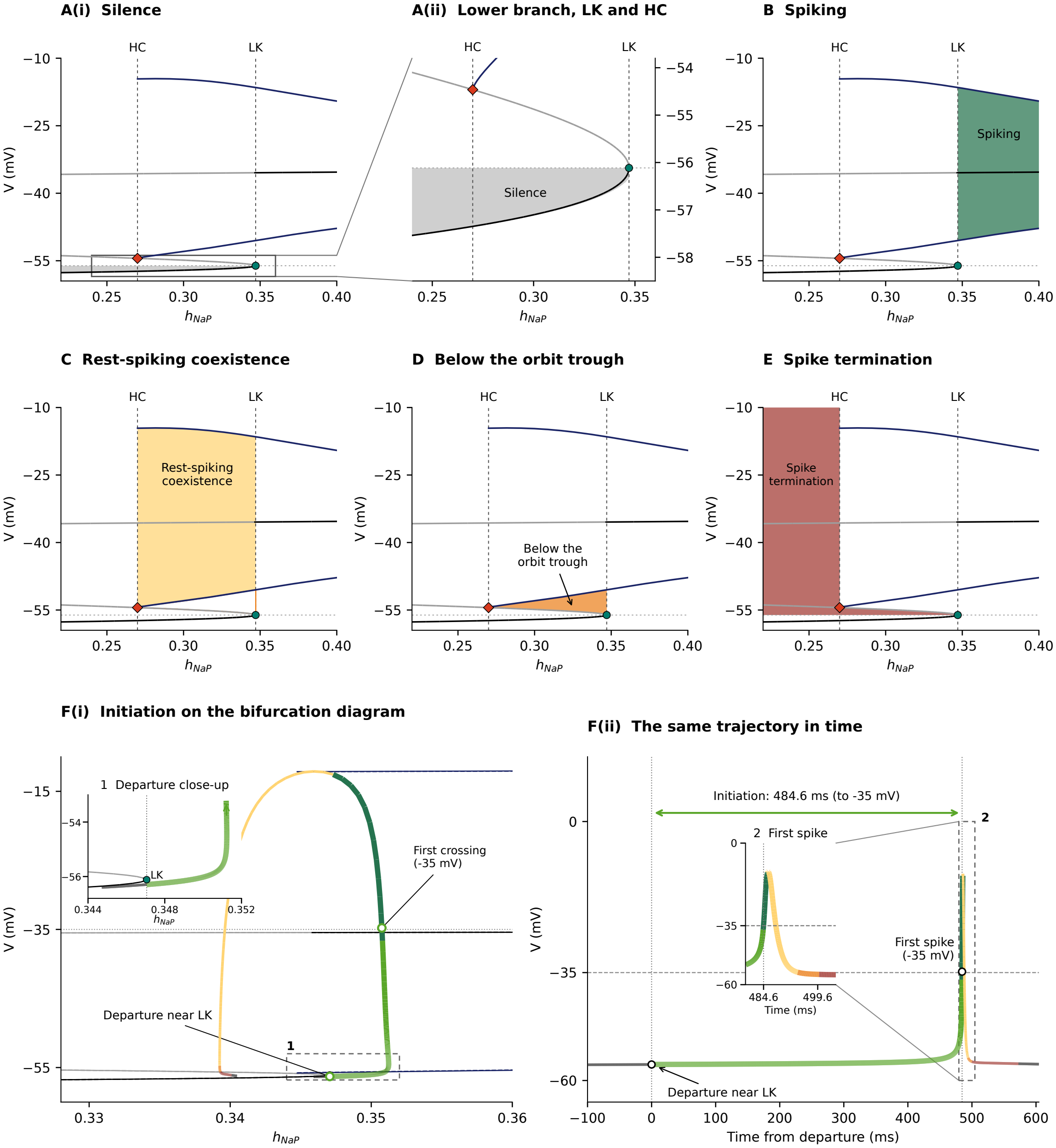


Figure S7: **Classification of instantaneous neuronal dynamical states.** Black and gray curves show stable and unstable fast-subsystem equilibria, respectively; dark blue curves show the voltage extrema of the periodic-orbit family. Teal circles mark the lower knee (LK), and red-orange diamonds mark the homoclinic point (HC). (A–E) Shaded regions illustrate the classification used in main Figs. 2, 3, and 5 and detailed in Supplementary Materials and Methods: silence (gray), spiking (dark green), rest–spiking coexistence (yellow), the subdivision below the orbit trough (orange), and spike termination (red). A(ii) enlarges the boxed region in A(i). (F) Spike onset shown in the bifurcation plane (i) and in time (ii). Light green marks initiation from departure near LK to the first upward crossing of $-35$ mV, lasting 484.6 ms in this example, which is followed by dark green spiking and yellow rest-spiking coexistence here. Insets enlarge the departure and first spike. Dashed and solid bifurcation curves in (i) show the structures at departure and at the first spike, respectively.

### Interactive Supplements

The following interactive figures are available online through the links below. Each HTML file contains its own data and can also be downloaded and explored offline in a web browser with JavaScript enabled.

**Figures 1–2: Spike shape and neuronal dynamics.** `fig1_fig2_interactive.html` allows readers to vary tonic drive and spike-shape conductance, explore the activity map, and follow voltage trajectories relative to the bifurcation structure. The switch in the heading selects spike-height or AHP modulation within the same file. Switching modes resets the simulation to the selected mode's initial state.

**Figure 3: Intrinsic ramping bursts.** `fig3_interactive.html` provides interactive views of neuronal trajectories and changing bifurcation structures for spike-height and AHP dynamics, complementing main Fig. 3 and Fig. S2.

**Figure 5: Network burstlets and bursts.** `Fig5_animated.html` allows readers to explore representative burstlet and burst cycles and the evolution of neuronal trajectories relative to their changing bifurcation structures, complementing main Fig. 5.
